# tclock: donor-level inference for transcriptional timing shifts

**DOI:** 10.64898/2026.12.28.777173

**Authors:** Ariana Rahman, Md. Tauhidul Islam

**Affiliations:** College of Health Solutions, Arizona State University, Tempe, AZ 85287, USA; Department of Radiation Oncology, Stanford University, Stanford, CA 94305, USA

## Abstract

**Motivation:** Tools placing bulk RNA-seq samples on a time course leave inference on timing shifts to the user.

**Results:** tclock places each donor’s control and perturbed samples on a shared reference built from other donors, both arms pooled, and estimates their paired shift in time units, with a donor-level interval and exact test reporting its smallest attainable *P* value. To our knowledge, no tool provides this for bulk samples. Treating a donor’s pairs as independent rejected true nulls in up to 34% of simulations. Of five shifts built into a dense series, tclock recovered every direction and 62–75% of the known offsets on the pooled reference. Under a hypoxia mimetic, monocytes of seven donors were placed 2.8 h behind controls (2.1 to 3.6 h; *P* = 0.016).

**Availability and implementation:** Python package (MIT) at https://github.com/arianarahman/tclock; version 0.2.1 at https://doi.org/10.5281/zenodo.25727863.

**Supplementary information:** The supplementary sections, figures and tables are in the supplementary file of this preprint.

## 1 Introduction

Many perturbations act on the timing of a transcriptional programme. A knockout can delay the response of a T cell to stimulation, and a drug can stall a differentiation. In a time-course RNA sequencing (RNA-seq) experiment such an effect appears as many differentially expressed genes at the timepoints where expression changes fastest and few elsewhere, and the gene list does not say that the perturbed cells are, for example, half a day behind. A shift in time is one number, in physical units, that can be compared between perturbations and between studies.

Placing a sample on a reference time course is established. RAPToR stages a bulk sample by its correlation with an interpolated reference series, and its authors compared, in a drug-dose series in *C. elegans*, the ages of treated and control samples within replicates (Bulteau and Francesconi 2022). cellAlign, Genes2Genes and TrAGEDy align two single-cell trajectories by dynamic time warping or dynamic programming (Alpert et al. 2018; Laidlaw et al. 2025; Sumanaweera et al. 2025). Pseudotime can be compared between conditions (Roux de Bézieux et al. 2024), with Lamian modelling the variation between samples (Hou et al. 2023), and in pooled CRISPR screens with a single-cell read-out (Datlinger et al. 2017) a perturbation has been scored by its shift in pseudotime against non-targeting cells (Wang et al. 2024). Gene-level methods date the divergence of two time courses (Yang et al. 2016).

For bulk samples these tools return positions, alignments or gene-level scores, and leave the inference on a shift to the user. Two things are missing for the design most laboratories can afford, in which a few donors each give a perturbed and a control sample at every timepoint. The first is the unit of replication. The pairs that one donor contributes share that donor, and treating them as independent replicates is pseudoreplication (Hurlbert 1984), the error already documented for cells in single-cell differential expression (Squair et al. 2021; Zimmerman et al. 2021). The second is a test of whether the arms differ in anything other than timing. The natural statistic, the distance of a sample from the trajectory, turns out to report how the reference was built.

Here we describe tclock, which brings donor-level inference to timing shifts in bulk samples. Each donor’s control and perturbed samples are placed on the same trajectory, built from the other donors with both arms pooled, so that neither arm sets the scale on which both are read. The paired differences in position are averaged within the donor before any inference, and the shift is reported in units of time with a model-based interval, an exact test and the smallest *P* value that test can attain. To our knowledge, no existing tool provides this combination for bulk samples. tclock also provides a test of whether donors share a difference that the path cannot express, in place of a distance statistic that we show to reflect the reference, and a calibration of the profiles of a pooled screen against control cells resampled to the same number of cells. We apply it to 20 bulk RNA-seq comparisons, twelve from seven public studies and eight from five series added by a rule fixed in advance, and to a pooled CRISPR screen, check its hours against known time in a densely sampled series, and compare it with RAPToR, cellAlign and Genes2Genes.

## 2 System and methods

### 2.1 Time-course data

We analysed seven public bulk RNA-seq series in which a perturbed and a control arm were sampled from the same donors or biological replicates at the same timepoints (Table 1). They give twelve comparisons, nine from four studies with three donors or replicates and three from studies with six to nine donors. Within each series, features with more than one count per million (CPM) in at least *m* samples were kept (*m* between 3 and 9; Supplementary Table S1). Counts were converted to log_2_(CPM + 1), centred per gene, and then centred within each donor or replicate, which removes a donor’s constant offset from both of its arms. Three series number their replicates in place of naming donors, and Supplementary Section S1 and Table S23 document how these were matched. For GSE231458 we used the nine donors listed in the Gene Expression Omnibus (GEO) record. A series whose knockout clones have no matched control (Antón-García et al. 2023) was examined and not included (Supplementary Section S8).

**Table 1.** The seven time-course series of the primary analysis. In each, the perturbed and control arms were sampled from the same donors or biological replicates at the timepoints listed.

| Series and source | Cells | Perturbed arm | Control arm | Units | Timepoints | Samples |
|---|---|---|---|---|---|---|
| GSE266618<br>Datlinger et al. (2025a,b) | Human CAR T cells stimulated with CD19<sup>+</sup> tumour cells; CD8 and CD4 cells analysed separately | RHOG knockout | Safe-harbour locus edited | 3 donors | 0, 24, 72, 168, 240 h | 60 |
| GSE272885<br>Zhou et al. (2026)<br>Renauer et al. (2026) | Human CAR T cells co-cultured with cancer cells | NR4A1, SOCS3 or both knocked out | Control guide | 3 replicates | 0, 6, 24, 72 h | 48 |
| GSE305767<br>Ren et al. (2026)<br>Wang et al. (2025) | Mouse embryonic stem cell-derived motor neurons | GSK-J4 | Untreated | 3 replicates | 96<sup>a</sup>, 104, 120, 144 h | 21 |
| GSE209876<br>Bebelman et al. (2024a,b) | Mouse hepatoblast-derived hepatocytes | Rab35 siRNA;<br>scrambled siRNA | Scrambled siRNA;<br>lipid only | 3 replicates | Days 1, 2, 3, 4, 5 | 45 |
| GSE165998<br>Hussain et al. (2022)<br>Smith et al. (2022) | Human monocytes | DMOG | Untreated | 7 donors | 0<sup>a</sup>, 2, 10, 24 h | 49 |
| GSE231458<br>Reilly et al. (2024a,b) | Resting human CD4 T cells | Oleic acid | Ethanol vehicle | 9 donors | 0.5, 3, 24, 48, 72 h | 90 |
| GSE168126<br>Bodas et al. (2021)<br>Walters (2021) | Human bronchial epithelial cells at an air–liquid interface | NICD3 lentivirus | GFP lentivirus | 6 donors | Days 0, 3, 5, 7 | 48 |

<sup>a</sup>Control arm only. The timepoint enters the reference path and forms no pair. CAR, chimeric antigen receptor; DMOG, dimethyloxalylglycine; GFP, green fluorescent protein; NICD3, NOTCH3 intracellular domain; siRNA, small interfering RNA.

To add comparisons without choosing them by their results, we fixed a rule before running any: among 807 GEO series whose design we screened automatically, a series qualified when at least six donors each gave both arms at three or more common timepoints of a course with four or more. Five further series qualified and give eight comparisons, all reported (Supplementary Section S7): GSE129486 (Slowikowski et al. 2019, 2020), GSE146532 (Veerati et al. 2020a,b), GSE327348 (Wagner et al. 2026), GSE210223 (Kato et al. 2022a,b) and GSE299837 (Dang et al. 2025a,b). The first follows synovial fibroblasts of seven donors over nine timepoints in 24 h after tumour necrosis factor (TNF), with or without interleukin-17A (IL-17A), and its TNF arm also serves as a benchmark of known time (Section 5.3).

### 2.2 Pooled screen

GSE263761 is a CRISPR droplet sequencing (CROP-seq) screen of 135 transcription and chromatin regulators in RAW 264.7 macrophages infected with *Listeria*, with three 10x lanes at each of 0, 6 and 24 h (Traxler et al. 2025a,b). A knockout was placed in a lane when at least ten cells carried its guides there and scored when it was placed in at least four lanes, which left 134 knockouts.

### 2.3 Simulated experiments

Simulations were built from the control CD8 samples of GSE266618. The mean profile at each of the five timepoints defines a trajectory, with linear interpolation between timepoints. Simulated donors carry a per-gene offset, per-gene noise, a small random pace and their own shift *δ_i_* ∼ *N*(*δ, τ*^2^), whose spread *τ* sets how much the pairs of a donor share (*τ* = 1 h unless stated otherwise). A departure adds one vector, in a random direction, to every perturbed sample, its length given as a fraction of the distance the trajectory covers in 12 h on average. Every simulated experiment went through the preprocessing and estimation applied to the real data. Coverage and recovery were also simulated from the untreated monocytes of GSE165998 (Supplementary Section S3).

### 2.4 Other methods

RAPToR (Bulteau and Francesconi 2022) was given the samples and held-out reference samples that tclock uses, in the form its documentation asks for (expression not centred per gene, quantile-normalised and log-transformed), and its ages were passed to the estimator of Section 3.3; the four choices in which the two procedures differ were also changed one at a time (Supplementary Section S5). Linear mixed models were fitted with lme4 (Bates et al. 2015) (Supplementary Section S3). cellAlign (Alpert et al. 2018) was run with the control arm as reference and the perturbed arm as query and, as a null, with each control donor against the remaining control donors. Genes2Genes (Sumanaweera et al. 2025) was run on the genes given to cellAlign, with 15 time bins.

## 3 Algorithm

### 3.1 Placing a sample on a reference path

Let **m**_1_, …, **m***_T_* be the mean log-expression profiles of the reference samples at times *t*_1_ *< · · ·< t_T_*, restricted to the *G* genes with the largest variance across them (*G* = 2000 by default). The path is the polyline through these profiles, sampled at *N* = 801 points with an equal number on each segment. Each point is centred across genes and scaled to unit length, giving **p***_j_* at time *τ_j_*. A sample **x** is centred and scaled in the same way to 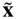 and placed at the point that correlates best with it (Fig. 1a),

**Figure 1.**
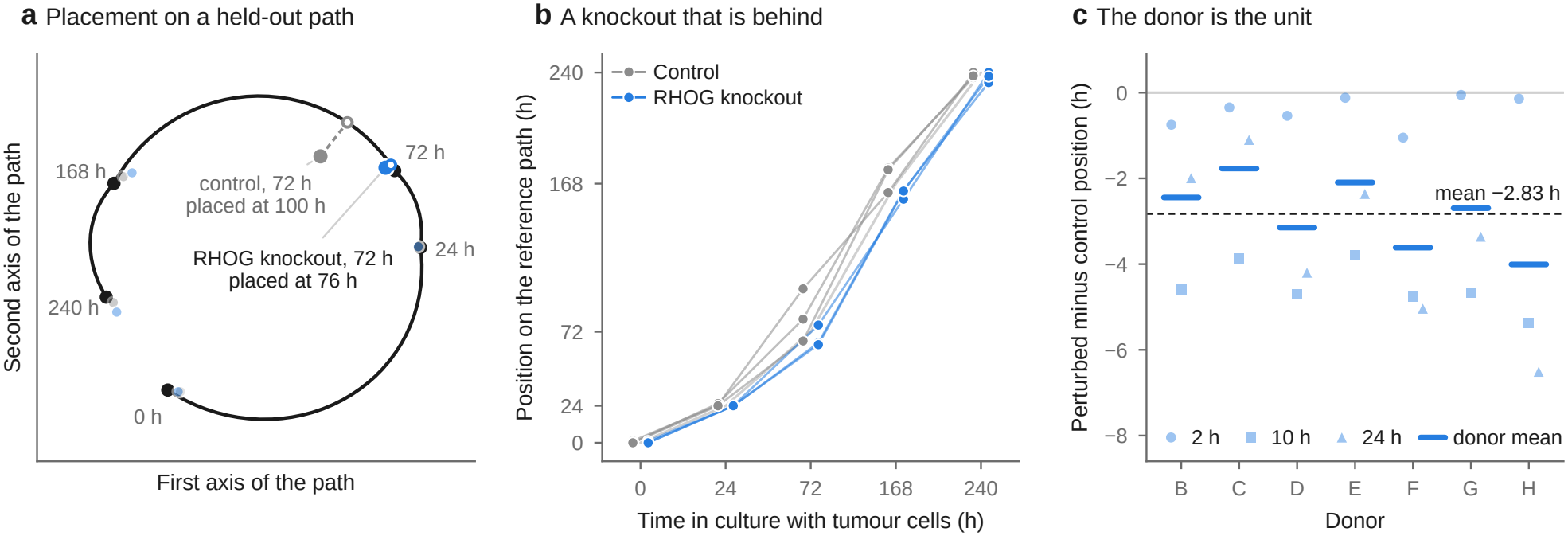
The method. **(a)** The ten CD8 CAR T-cell samples of one donor and the reference path built from the other two donors, on the first two principal axes of the path. Each sample is placed at the point of the path it correlates best with; the 72 h pair is marked. **(b)** Position against sampling time for both arms of all three donors. **(c)** DMOG in monocytes: the paired difference at each timepoint and its mean for each of seven donors. The donor means are the units of the analysis.

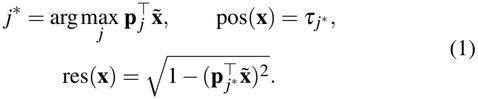

The position is in the units of the reference times. The residual is the sine of the angle between the sample and the path. Neither depends on the scale or offset of the sample. Both depend on the reference, so tclock reports differences between matched samples (Fig. 1b).

### 3.2 A reference that is held out and pooled

The path used for donor *i* is built from the samples of every other donor, with both arms pooled at each timepoint. Holding the donor out stops a sample from drawing the path towards itself. Pooling the arms means that the path, the genes it uses and the centring are all unchanged when the two arms of any donor are exchanged, which the exact test below requires, and that neither arm lies closer to the path by construction (Section 5.5). Where the arms differ the pooled path runs between them; Section 5.2 measures the effect on the estimate.

### 3.3 The paired shift, with the donor as the unit

Let *d_it_* be the position of donor *i*’s perturbed sample minus that of its control at timepoint *t*, for every timepoint at which both arms were sampled, and *D_i_* the mean of *d_it_* over those timepoints (Fig. 1c). The estimate is 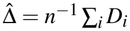 over the *n* donors, a summary measure in the sense of Matthews et al. (1990). Its 95% interval is the Student *t* interval on the *D_i_*, with *n−* 1 degrees of freedom; it assumes roughly normal donor means and is the model-based part of the inference. The test is an exact sign-flip test. If the perturbation does nothing, the arms of a donor are exchangeable; exchanging them reverses the sign of *D_i_* and, with a pooled reference, changes nothing else. The two-sided *P* value is therefore the share of the 2*^n^* sign assignments whose mean is at least as large in absolute value as the observed one. It is exact under that exchangeability, it refers to one comparison, with no adjustment across comparisons, and its smallest attainable value is 2*/*2*^n^*, which is 0.25 for three donors and 0.031 for six (Phipson and Smyth 2010); tclock reports this floor beside every *P* value. Exactness rests on the pooled reference, since with a control-only reference exchanging the arms of one donor would change the paths of the others; control-only results are given as sensitivity estimates.

### 3.4 A test for departure from the path

Let 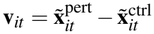 and let **B** be an orthonormal basis of the linear span of the path, which has at most *T* dimensions. Whatever the path can express, a movement along it however curved, is removed by **w***_it_* = (**I** *−***BB***^⊤^*)**v***_it_*. The **w***_it_* are scaled to unit length, averaged within donor and scaled again to give one direction **u***_i_* per donor. The statistic is the mean pairwise cosine

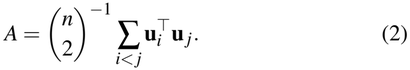

Each held-out path keeps its own genes, so the **u***_i_* are written on all genes, with zeros where a path has none, and donors are compared gene by gene. Noise in thousands of genes points in unrelated directions in different donors, so *A* is near zero unless the donors leave the path the same way. Swapping the arms of a donor reverses **u***_i_*, so the same sign-flip argument gives an exact one-sided *P* value with floor 2*/*2*^n^*.

### 3.5 Calibration for pooled screens

In a pooled screen the profile of a perturbation is the sum of the cells that carry its guide in a lane, a number that varies between perturbations by an order of magnitude. For each lane the path is built from the non-targeting cells of the other lanes, and the lane’s own non-targeting cells are split at random into two halves, each resampled into control groups of 10 to 150 cells. From the first half, the mean and the log standard deviation of position and of residual are fitted as quadratics in the logarithm of group size. A perturbation is scored as a *z* value against that fit at its own number of cells, combined over its *L* lanes as 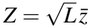, and the null distribution of *Z* is drawn from groups of the second half in the same lanes and at the same numbers of cells (Supplementary Section S6).

## 4 Implementation

tclock is a Python package that depends only on NumPy, SciPy and pandas. `make_path` and `place` build a path and place samples; `estimate` returns the shift, its interval, the exact *P* value and its floor for any grouping of pairs into units; `test_departure` gives the agreement in direction; `PooledCalibration` fits the control-group model. The repository holds 44 unit tests and one script per table and figure, each starting from the files deposited in GEO.

## 5 Results

### 5.1 The donor as the unit controls the false-positive rate

Whether pairs can stand in for donors depends on how much the pairs of one donor share, which we varied in simulation through the spread of the donors’ own shifts (Fig. 2a,b; Supplementary Table S4). When the perturbation had no effect on average, the sign-flip test on pairs rejected at 0.05 in 6% of three-donor experiments if a donor’s pairs were unrelated, in 10% at an intraclass correlation of 0.12, in 15% at 0.20 and in 33% at 0.58; with six donors the rate reached 34%, at 0.65. With the donor as the unit the test rejected in at most 5% of experiments and the interval covered its target in 92 to 98% at every correlation. A linear mixed model with a random intercept for the donor, the usual specification, behaved as the test on pairs did, with 6 to 37% false positives. Letting the effect of the perturbation differ between donors brought it to 3 to 7%, but that fit was singular in 47% of three-donor experiments at a correlation of 0.20, and simulations rebuilt from the monocyte series gave the same picture (Supplementary Tables S15 and S16).

**Figure 2.**
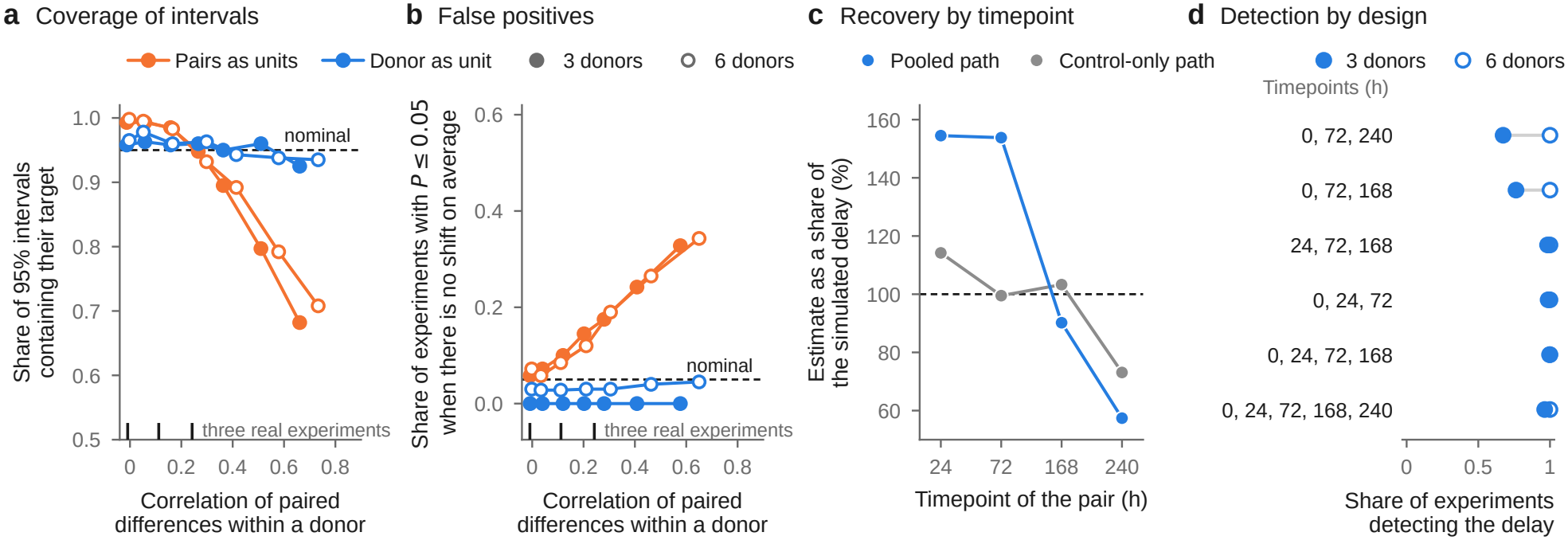
Simulated experiments. **(a)** Share of nominal 95% intervals that contained their target under a 12 h delay, against the correlation of paired differences within a donor, for a *t* interval on pairs and one on donor means. Ticks mark the correlations estimated in the three real experiments with six or more donors. **(b)** Share of experiments in which the exact sign-flip test gave *P≤* 0.05 when the perturbation had no effect on average; with three donors the floor of the test on donors is 0.25. **(c)** The estimate at each timepoint as a share of a simulated 12 h delay, on a path built from both arms and on one built from the control arm alone. **(d)** Share of experiments in which the interval on donor means excluded zero for a 12 h delay, by the timepoints of the design.

The correlation was *−*0.01, 0.11 and 0.24 in the three real experiments with enough donors to estimate it (Supplementary Table S5), a range in which the test on pairs rejected a true null in 6 to 16% of simulated experiments. It cannot be estimated from three donors, so in the commonest design the assumption behind an analysis of pairs cannot be checked. Lee et al. (2026) show for single-cell data that the way conditions are assigned determines the unit of analysis; when a donor gives several pairs, the correlation between them matters as well. Of the twelve primary comparisons below, nine rest on three units and three on six to nine (Fig. 3).

**Figure 3.**
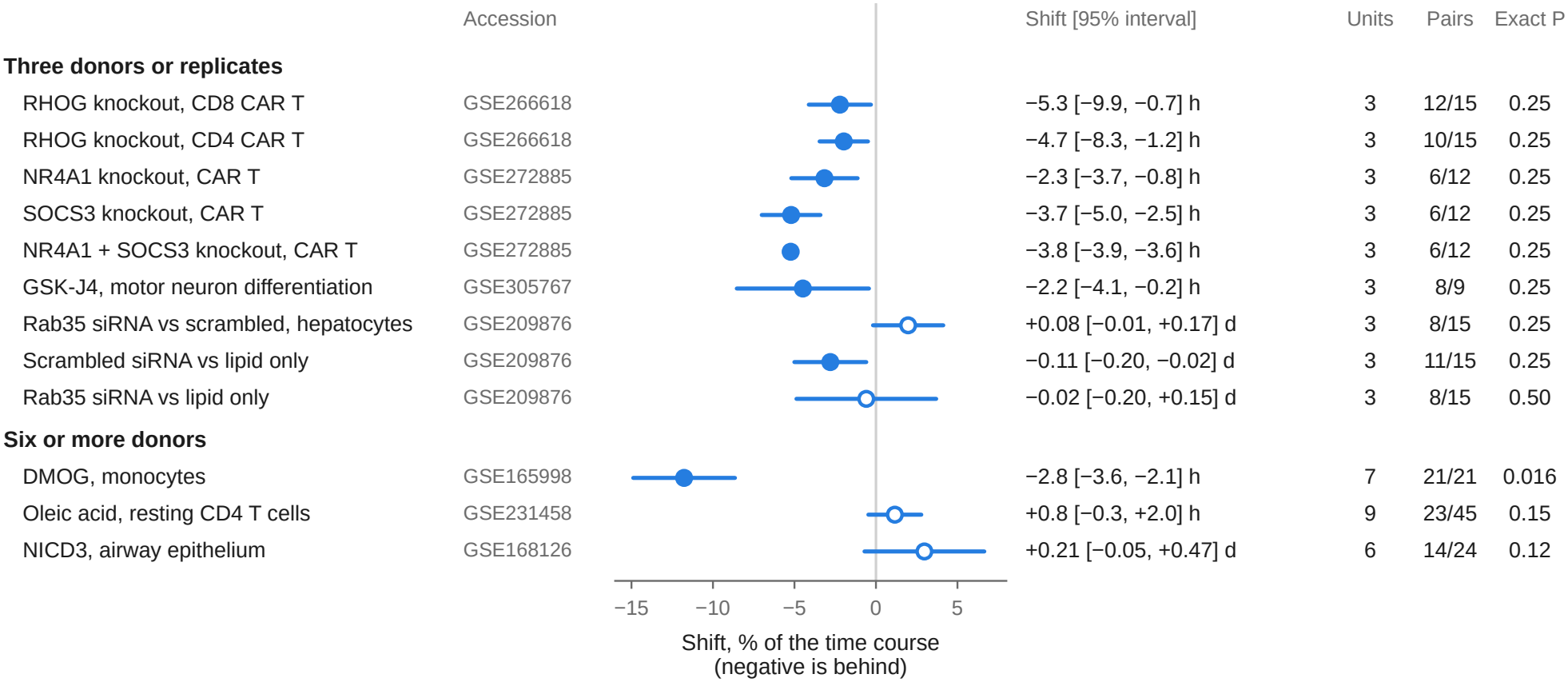
Twelve comparisons from seven studies. Points are the mean paired difference in position as a percentage of the span of the time course, with 95% *t* intervals on the means of donors or replicates, which are model-based; filled points have intervals that exclude zero. The columns give the estimate in its own units, the number of units, the number of pairs with the sign of the estimate, and the exact two-sided sign-flip *P* value of that comparison. With three units its floor is 0.25, so the interval and the exact test are read together.

### 5.2 Recovery of a simulated delay by reference and design

The next choices are the reference and the timepoints. A simulated delay of 12 h, present from 24 h onwards, was returned as 11.7 h on average with a control-only reference (98%) and as 13.7 h with the pooled reference (114%; Fig. 2c; Supplementary Table S6). Over delays of 3 to 24 h the control-only path returned the simulated mean within 3% and the pooled path, whose timepoints lie between the two arms where they differ, returned 109 to 118% of it; the same held for a second trajectory, built from the monocyte series (Supplementary Table S16). The pooled path treats the arms alike and the control-only path is free of this pull between them, so we give both estimates. The design matters more than the reference (Fig. 2d; Supplementary Table S7). With three donors and timepoints at 0, 24 and 72 h, the interval excluded zero in 99% of experiments, against 67% with timepoints spread to 0, 72 and 240 h, so timepoints close to the expected shift serve best. Six donors detected the delay in every experiment under every design.

### 5.3 Hours checked against time itself

We also checked positions against real sampling times. The time at which a control sample was taken is a benchmark for position. On paths built from the controls of the other donors, positions followed sampling times in all nine control series (rank correlations 0.97 to 0.98; Supplementary Table S18). In the TNF arm of the fibroblast series we withheld each sample’s own timepoint from each of 126 thinned references, with that sample kept out of the filtering and centring of genes (Fig. 4a; Supplementary Section S2; Supplementary Table S20). With reference timepoints 4 to 6 h apart on either side, a sample was placed within 1.0 to 1.3 h of its sampling time on average, against 2 h for naming the nearer timepoint. The error was 2.5 h at gaps of 10 to 12 h and about 5 h from 18 h, so the accuracy of a position follows the density of the reference, and timepoints no more than about 6 h apart are the design to aim for in a response of this pace. With sparser references tclock is used for the difference between paired samples.

**Figure 4.**
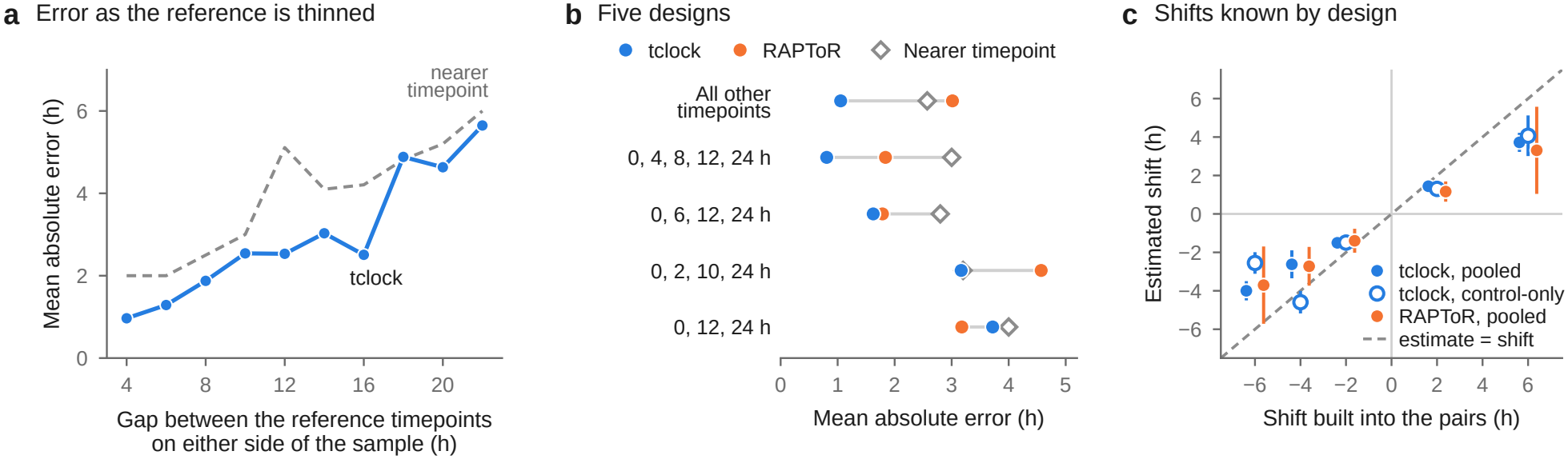
Hours checked against time in a densely sampled series (TNF arm of GSE129486; seven donors, nine timepoints). **(a)** Mean absolute error in the position of a sample whose own timepoint is not in the reference, against the gap between the reference timepoints on either side of it, over 126 thinned references; dashed, the error of naming the nearer of those two timepoints. **(b)** The same error for five references, for tclock and for RAPToR given its recommended input. **(c)** Shifts built into the pairs, by taking a donor’s own sample 2, 4 or 6 h earlier or later as the perturbed sample, and their estimates with 95% intervals on donor means.

A shift is a difference between two positions, and errors that a pair shares cancel. We therefore built shifts of known size into the same arm: a donor’s own sample taken 2, 4 or 6 h earlier or later stood in for the perturbed sample (Fig. 4c; Supplementary Table S21). All five shifts were returned with the right sign and at the floor of the exact test (*P* = 0.016), at 62 to 75% of their size on the pooled reference (a delay of 2 h as 1.5 h and one of 6 h as 4.0 h) and at 43 to 115% on the control-only reference. None of the 95% intervals contained the built-in shift, because an interval describes how the difference in reference position varies between donors, whereas the step from reference position to elapsed time, which this benchmark measures, is shared by all donors.

RAPToR, given its recommended input and the same donors and timepoints, returned the five shifts at 55 to 70% with intervals 1.4 to 4.5 times as wide, and its error on withheld timepoints was larger than that of tclock for four of five references (1.8 to 4.6 h against 0.8 to 3.2 h; Fig. 4b). On the twelve comparisons its ages, passed to the same estimator, kept the sign of all eight shifts whose tclock interval excluded zero, four with an interval that excluded zero, and monocytes given dimethyloxalylglycine (DMOG) were again behind in all seven donors (*−* 1.3 h; *P* = 0.016; Supplementary Table S17). Its sizes were 0.05 to 0.9 of ours in the chimeric antigen receptor (CAR) T-cell, motor neuron and monocyte series. Replacing its spline by a polyline, with its own input, correlation and genes, brought them to 0.5 to 1.4 of ours, so the two tools differ mainly in the interpolation.

### 5.4 Twenty comparisons from twelve public series

We then turned to public perturbation data. Figure 3 gives the twelve primary comparisons on one axis, with the donor or replicate as the unit (Supplementary Table S2). All five CAR T-cell knockouts were behind their controls, by 2.0 to 5.2% of the time course: RHOG knockout by 5.3 h in CD8 cells (95% interval 0.7 to 9.9 h) and 4.7 h in CD4 cells from the same donors, and the NR4A1, SOCS3 and double knockouts of an independent study by 2.3, 3.7 and 3.8 h. Each interval excludes zero, and each exact *P* value is 0.25, the floor for three units. The two studies agree: all three donors of one and all three replicates of the other were behind, and the direction held in each of 1000 random matchings of the replicate numbers (Supplementary Section S1 and Table S23).

In the studies with more donors, the hypoxia mimetic DMOG put monocytes 2.83 h behind untreated cells of the same donor (2.08 to 3.57 h), in 21 of 21 pairs and all seven donors, with *P* = 0.016 at the floor for seven; against a control-only reference the estimate was 1.59 h (0.77 to 2.40 h). In resting CD4 T cells, oleic acid drew a response off the path that nine donors shared (Section 5.5), and its timing estimate was inconclusive, +0.83 h (*−*0.33 to +1.99 h; *P* = 0.15 with a floor of 0.004). The NOTCH3 intracellular domain (NICD3) in airway epithelium gave +0.21 days (*−*0.05 to +0.47; *P* = 0.12).

The other two series have three replicates. The KDM6 inhibitor GSK-J4 put differentiating motor neurons 2.2 h behind untreated cells (0.2 to 4.1 h). In hepatocytes a scrambled small interfering RNA (siRNA) moved cells by *−*0.11 days (*−*0.20 to *−*0.02) against lipid alone, as far as the Rab35 siRNA moved them against the scrambled one (+0.08 days; *−* 0.01 to +0.17), which shows why the control has to match the manipulation.

Eight further comparisons came from the five series selected by rule (Supplementary Table S19). With IL-17A at 10 ng/mL the projected position of TNF-stimulated fibroblasts was 1.33 h ahead of TNF alone on the pooled reference (0.58 to 2.09 h; 42 of 56 pairs; nominal *P* = 0.016, the floor for seven donors) and 1.23 h ahead on the control-only reference. The donors also agreed strongly in a direction outside the path (*A* = 0.65; *P* = 0.016), so the response may combine a shift in timing with a change that the path does not express. At 1 ng/mL the estimate was +0.37 h (−0.26 to +0.99 h). In the other six a stimulus was set against unstimulated cells: rhinovirus or SARS-CoV-2 (two sets of donors) against mock infection in bronchial epithelium, and a sphingomyelin, lipopolysaccharide or vehicle in macrophages. When one arm responds and the other rests, a position on the pooled path measures how far a sample has responded rather than a time, so these comparisons mark the scope of the method (Supplementary Section S7).

The sign of every estimate whose interval excluded zero was the same against a control-only reference and with 200, 500 or 5000 genes (Supplementary Table S3). Sizes varied with the number of genes, and 2000 is used throughout. In an ablation that left the donor in its own path, or dropped the centring within donor, no estimate changed sign, and each part brought the known shifts closer to their size (Supplementary Table S22). Thinning the CD8 libraries from a median of 30.7 million reads left the estimate in place down to 0.9 million reads (Supplementary Table S9). The differences at each timepoint locate an effect in the course (Supplementary Fig. S1; Supplementary Table S8): RHOG-knockout CD8 cells were 13.8 and 10.8 h behind at 72 and 168 h and within 1.2 h of controls elsewhere.

### 5.5 Distance from the path reflects the reference; direction is shared by donors

Two arms can also differ in a way that no movement along the time course explains. A sample that leaves the trajectory should lie further from the path, so the natural test of a departure compares the distance of the two arms. In the real data the answer of that test was set by the reference (Fig. 5b; Supplementary Table S11). Against a path built from the control arm, the perturbed arm was further from the path in all twelve comparisons; against the pooled path the differences lay between *−*0.06 and +0.08. The cause is the centring within donor, which places the mean difference between the arms inside the span of the control profiles (Supplementary Section S4): a control-only path is centred on the control arm, and the perturbed arm is displaced from it whether or not it has left the trajectory.

**Figure 5.**
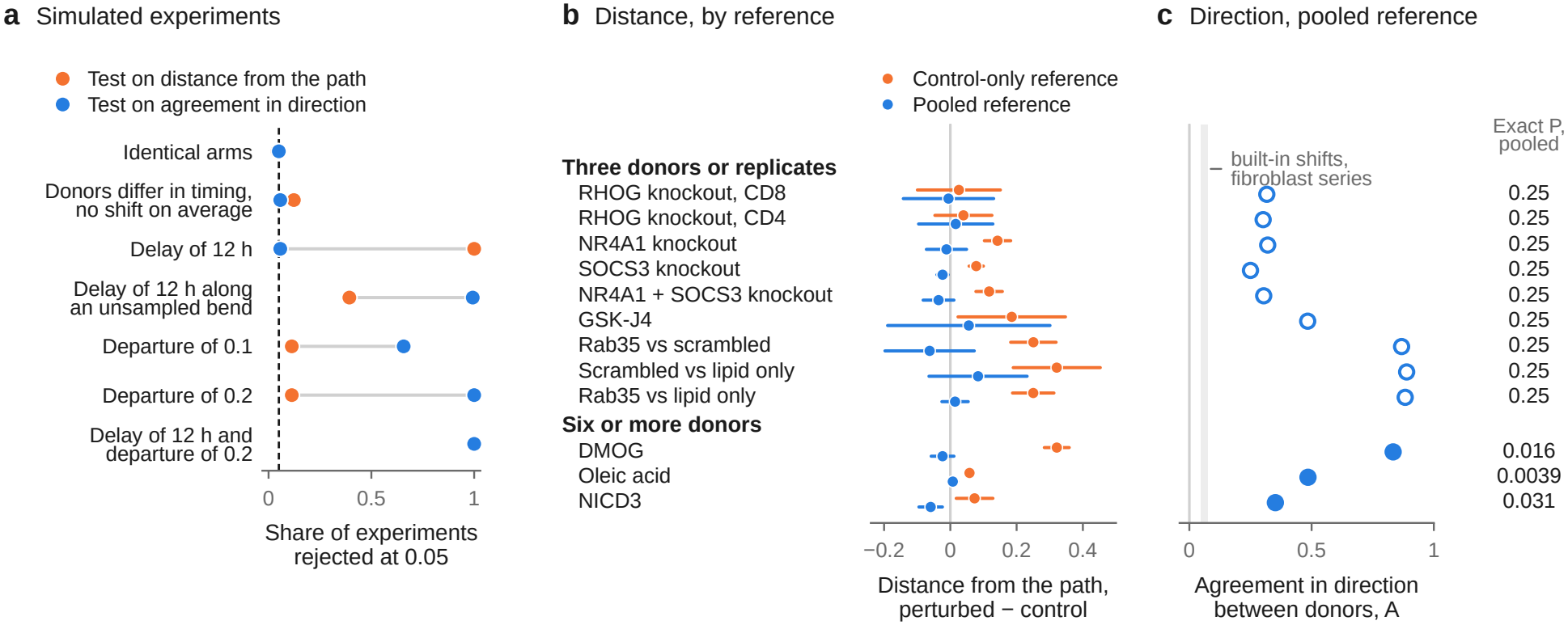
Distance and direction. **(a)** Simulated experiments with seven donors and a pooled reference: the share in which a paired test on distance from the path and the test on agreement in direction gave *P≤* 0.05 (dashed line, 0.05). A departure of 1 is the distance the trajectory covers in 12 h. **(b)** The difference in distance between the arms of each real comparison, with its 95% interval, against a control-only and against a pooled reference. **(c)** Agreement in direction between donors on the pooled reference. Filled points have *P ≤* 0.05; the exact *P* value is given at the right and has a floor of 0.25 with three units. The band is the range of *A* for the shifts built into the fibroblast series (Fig. 4c); it belongs to that series.

Pooling the arms removes that asymmetry and leaves a second problem, which simulation shows (Fig. 5a; Supplementary Table S10). The distance of a sample depends on where along the path it lies, and a pure delay of 12 h was called a departure by the distance test in every simulated experiment, whereas a departure with no delay was detected in 11%. On the pooled path, the agreement in direction was significant in 5 to 6% of experiments when the arms were identical, when donors differed in timing with no shift on average, and under a pure delay, and in 66% and 100% for departures of 0.1 and 0.2 of the distance the trajectory covers in 12 h. The test is defined on the pooled path, because on a control-only path the projection removes the component that the donors share.

A significant agreement shows that donors share a difference that the sampled path cannot express. That includes a movement along a bend of the trajectory between sampled timepoints: when the 24 h timepoint was left out of the simulated design, a pure delay gave a significant agreement in 99% of experiments, against 6% with that timepoint sampled, and the five shifts built into the fibroblast series, which hold a shift in time and nothing else, gave a small agreement (*A* = 0.05 to 0.07), significant in three. Sampling the bend therefore separates the two cases, and *A* is compared within a series.

In the real data the agreement on the pooled path was 0.25 to 0.89 in all twelve comparisons (Fig. 5c). In the three experiments with six or more donors, where it can be tested, it was at the floor of the test: DMOG (*A* = 0.83, *P* = 0.016), oleic acid (*A* = 0.49, *P* = 0.004) and NICD3 (*A* = 0.35, *P* = 0.031). DMOG thus delayed monocytes and also changed them in a shared direction.

### 5.6 Trajectory alignment

Trajectory alignment is the closest alternative, so we ran it on the same data. cellAlign also found the delays (*−*19.3 and *−*18.9 h for the RHOG knockout in CD8 and CD4 cells and *−*3.7 h for DMOG; Supplementary Fig. S2; Supplementary Table S12), as one offset per comparison with no interval. When each control donor was aligned against the other control donors, the offsets were as large as the effects (*−*19.1 to +13.7 h in the first study), because an alignment of pooled arms carries the difference between donors into the offset. Genes2Genes, designed for hundreds of cells per trajectory, reported no shift in four CAR T-cell comparisons.

### 5.7 A pooled CRISPR screen

The same placement extends to pooled screens once profiles built from different numbers of cells are made comparable. In the macrophage screen the position of a pooled profile depended on how many cells it was built from (Supplementary Fig. S3a): control groups of 10 to 150 cells were placed 7 to 11 h earlier than the pool they were drawn from, and the median knockout profile held 27 cells. Compared with the control pool of its lane, 96% of the 134 knockouts therefore had a negative raw shift; scored against control groups of their own size, 43% did (Supplementary Fig. S3b; Supplementary Table S13). In 500 mock screens built from control cells kept out of the fitting of the calibration, 4.2% of position scores had *P≤* 0.05 and a Benjamini–Hochberg false discovery rate of 0.1 gave 0.10 discoveries per screen; the real screen gave 13 knockouts on position and 25 on residual.

The knockouts furthest behind were Irf9, Ifnar1, Stat2, Jak1 and Tyk2, the type I interferon receptor and its signalling chain. Against the per-knockout results of the original study, which were not used at any step, the twelve knockouts that study could recognise from their transcriptomes at 24 h had larger residual scores in absolute value than the rest (median 7.8 against 0.9; one-sided Mann–Whitney *P* = 4 *×* 10^*−*4^) and larger position scores (2.7 against 0.8; *P* = 6 *×*10^*−*4^; Supplementary Fig. S3c; Supplementary Table S14). With three timepoints the scores are used to rank the knockouts, and a screen sampled more densely is the natural extension towards hours.

## 6 Discussion

tclock builds on an established operation, the placing of a sample on a reference time course. What is new is the inference built on it for the design in which each donor gives both arms at every timepoint: a reference that comes from the other donors and treats the arms alike, a paired shift averaged within the donor, and an interval and an exact test that take the donor as the unit. The direction test and the calibration of pooled profiles extend it to differences outside the path and to pooled screens.

The public data show how much the number of donors decides. With three units, delays of 2.0 to 5.2% of the time course had intervals that excluded zero and *P* = 0.25; with seven donors, a delay of 1.6 to 2.8 h in a 24 h course reached *P* = 0.016. For a new experiment these results favour six donors sequenced shallowly over three sequenced deeply.

The sign of every shift whose interval excluded zero in the twelve comparisons held across references, gene numbers and two ways of placing samples, and shifts of known size were all returned with the right sign (Section 5.3). Denser sampling, or a reference that models the curvature between timepoints, should bring sizes closer to elapsed time and would let the direction test separate a departure from a movement along an unsampled bend. The method is intended for comparisons in which the control arm itself moves along the time course and both references agree, and the direction test for experiments with at least six donors, read within a series. A prospective experiment with an independent read-out of timing would calibrate the sizes further.

In conclusion, tclock lets investigators estimate a paired shift in reference position, in units of time, and report it with a donor-level interval, an exact test and the smallest *P* value their design can attain, which to our knowledge no existing tool provides for bulk samples. We suggest reporting a shift with its interval, its *P* value, exact on the pooled reference when the arms are exchangeable, and the floor of the design, with the control-only estimate as a sensitivity analysis.

## Data availability

All data are public in GEO under the accessions cited in Table 1 and Section 2. The code, the tests and every table behind the figures are at https://github.com/arianarahman/tclock; version 0.2.1 is archived (Rahman 2026).

