## Supplementary information for "tclock: donor-level inference for transcriptional timing shifts"


---

Every number in the tables below is written by a script in the repository (https://github.com/arianarahman/tclock; version 0.2.1 archived at https://doi.org/10.5281/zenodo.25727863) from the files deposited in the Gene Expression Omnibus (GEO); the tables themselves are generated from those result files.

### Contents



| | |
|---|---|
| **S1 Data and preprocessing** | **1** |
| **S2 Estimation** | **2** |
| **S3 Simulated experiments** | **3** |
| **S4 Departure from the path** | **4** |
| **S5 Other methods** | **5** |
| **S6 Pooled screen** | **5** |
| **S7 Series added by a rule fixed in advance** | **6** |
| **S8 A series examined and not included** | **6** |



### S1 Data and preprocessing

**Series.** Supplementary Table S1 lists, for each comparison, the supplementary file of the GEO record that was used, the number of samples and units, the timepoints that enter the reference path, the timepoints at which both arms were sampled, the filter threshold $m$ and the number of features kept. A feature was kept when it had more than one count per million (CPM) in at least $m$ samples of its series. The deposited counts of GSE272885 are per transcript and were used as such. GSE209876 is deposited as one STAR gene-count file per sample, of which the fourth column (reverse strand) was used. The counts of GSE168126 were summed over rows that share a gene name.

**Arms and pairs.** In GSE266618 the CD8 and CD4 chimeric antigen receptor (CAR) T cells of the same three donors were analysed as two comparisons; they are not independent of each other and are never combined. The three knockouts of GSE272885 share one control arm. In GSE305767 the first stage (day 4, 96 h) was sampled in the untreated arm only and in GSE165998 the 0 h samples are untreated only; these timepoints enter the reference path and form no pair. In GSE209876 the arm deposited as “Mock” received the transfection lipid without small interfering RNA (siRNA). GSE231458 lists nine donors in its GEO record and its count matrix holds a tenth; the primary analysis uses the nine listed donors and Supplementary Table S3 gives the result with all ten.

**How replicates were matched.** The sample sheets of GSE266618, GSE165998, GSE168126 and GSE231458 name the donor of every sample. The other three number their replicates 1 to 3 in each arm at each timepoint, and samples with the same number were taken as one unit. In GSE209876 the deposited files carry the number of a time course (TC1, TC3 or TC5), which corresponds one to one to the replicate number in all 45 samples, so a number follows one time course through every day and arm. GSE305767 numbers its samples as biological replicates, and its publication (Ren et al. 2026) describes three biologically independent experiments at each stage. GSE272885 gives a number and no further description, and does not say whether the three replicates come from different donors. We therefore asked two things of the data (Supplementary Table S23). The first is whether a number tracks anything: each sample’s deviation from the mean of its arm and timepoint was compared between samples of different arms or timepoints, and the numbers were permuted within every arm and timepoint for the null. Samples that share a number were more alike in all three series, strongly in GSE305767 and GSE209876 and slightly in GSE272885. The second is what the estimates owe to the matching: the analysis, from centring to interval, was repeated for 1000 random matchings of the numbers within every arm and timepoint. The three knockouts of GSE272885 stayed behind their control in all three units in every matching, and their intervals excluded zero in 96 to 100% of matchings. The sign also never changed for GSK-J4, for the scrambled siRNA against lipid or for the Rab35 siRNA against the scrambled one. The first two of these have intervals that exclude zero as deposited and did so in 19% and 27% of random matchings, so their precision draws on the matching of samples from one preparation, which in these two series the file names, the publication and the agreement between samples support. The main text calls the units of GSE272885 replicates and not donors, and the test of Section S2 that combines them with the donors of GSE266618 takes them as independent preparations, which a matching of numbers cannot establish; its $P$ value is therefore exploratory.

**Normalisation.** Counts were converted to $\log_2(\mathrm{CPM}+1)$, each gene was centred across the samples of the comparison, and each gene was then centred within each donor or replicate across both arms and all timepoints. The second centring removes whatever a donor adds to all of its samples. It has two consequences that matter later. The reference profiles of a pooled, balanced reference sum to zero across timepoints, so a path through $T$ timepoints spans $T-1$ dimensions. And a path built from control samples alone contains the mean difference between the arms in its span (Section S4).

### S2 Estimation

**Reference path.** For the samples of donor $i$, the reference profiles are the means, at each timepoint, of the samples of all other donors, with both arms pooled (primary analysis) or with the control arm alone (sensitivity analysis). The $G$ genes with the largest variance across the reference profiles are kept, $G = 2000$ in the primary analysis. The path is sampled at 801 points, 200 per segment for a path through five timepoints, and each point is centred across genes and scaled to unit length.

**Estimates.** Supplementary Table S2 gives the primary estimate for every comparison and Supplementary Table S3 the estimate under each other choice: pairs after the baseline only, the later timepoints of the two CAR T-cell studies, a control-only reference, and 200, 500 or 5000 genes. The sign of every estimate whose interval excludes zero in the primary analysis is the same under every choice. The size is not: among those estimates it varies by up to 2.6-fold between 200 and 5000 genes (scrambled siRNA against lipid only). Whether the interval excludes zero changes under at least one choice of reference or gene number for five comparisons: NR4A1 knockout (interval includes zero against a control-only reference), GSK-J4 (includes zero at 200 and 500 genes), Rab35 against scrambled siRNA (excludes zero at 500 genes), scrambled siRNA against lipid only (includes zero against a control-only reference) and the NOTCH3 intracellular domain, NICD3 (excludes zero at 200 and 500 genes and against a control-only reference). It does not change for the other seven. Supplementary Table S8 and Supplementary Fig. S1 give the difference at every timepoint.

**Interval and test.** The two parts of the inference rest on different assumptions and are reported side by side. The 95% interval is a Student $t$ interval on the means of the donors or replicates; it is model-based, assuming those means to be roughly normal, and with three units it has two degrees of freedom. The sign-flip $P$ value is exact when the two arms of a unit are exchangeable under the null hypothesis and the reference is the pooled one, which is unchanged when the arms of any unit are exchanged. Each $P$ value refers to one comparison; none is adjusted for the number of comparisons in this paper, and comparisons that share donors or a control arm are not independent. With a control-only reference the path depends on which arm is called the control, and the sign-flip calculation holds that path fixed, so it is not exact there. Estimates and $P$ values on the control-only reference are therefore given as sensitivity estimates throughout (Supplementary Tables S3, S11 and S19).

**Correlation within a donor.** For each comparison with at least six donors, the paired differences were centred within timepoint and the intraclass correlation was estimated from a one-way analysis of variance on donor. Its $P$ value comes from permuting donors within each timepoint 20 000 times (Supplementary Table S5).

**Combining two studies.** Each donor's shift was expressed as a fraction of the span of its own study. GSE266618 contributed its CD8 series and GSE272885 the mean over its three knockouts within each replicate, giving six units. The sign-flip test over the six units is exact if the three replicates of GSE272885 are independent preparations, which its record does not state (Section S1), so its $P$ value is exploratory. All six units were behind their controls ($P = 0.031$, the floor for six). The size was combined over the two studies with the random-effects estimator of DerSimonian and Laird (1986).

**Read depth.** Every count of the CD8 samples of GSE266618 was thinned binomially to a fraction of its depth, five times per fraction, with the gene filter fixed at the full-depth set, and the analysis was rerun from the thinned counts (Supplementary Table S9).

**Samples of known time.** The time at which a control sample was taken is known, so the control samples test the placement itself. In each of the nine control series (the three knockouts of GSE272885 share one, and the hepatocyte series has two), every control sample was placed on a path built from the control samples of the other donors or replicates, first with every timepoint in the path and then with the sample's own timepoint removed, so that its position had to be read between the two neighbouring timepoints. Only interior timepoints can be removed, which leaves 101 samples. In this check the timepoint is withheld from the path after preprocessing: the sample and its timepoint take part in the gene filter and in the centring of genes and donors. A held-out sample was counted as placed between its neighbours when it lay further than 2% of the gap between them from both. The same samples were staged with RAPToR, given its recommended input, on a reference interpolated from the same reference samples (Section S5). Supplementary Table S18 gives the errors by series and the placements at every timepoint. Of the 101 samples, tclock placed 54 between their neighbours, with a mean error of 31% of the gap, and RAPToR 81, with 33%. The result depends on the sampling. All 18 hepatocyte samples, with a timepoint every day, were placed between their neighbours. None of the 14 monocyte samples was: with reference timepoints at 0 and 10 h or at 2 and 24 h on either side, the mean error was 8.0 h, against 5.0 h for naming the nearer timepoint. The next two paragraphs take up how the error depends on the gap, and what it means for a difference between two positions.

**Thinned references.** The tumour necrosis factor (TNF) arm of GSE129486 holds synovial fibroblasts of seven donors at 0, 2, 4, 6, 8, 10, 12, 18 and 24 h, dense enough to ask how the error depends on the design. A design is a subset of the nine timepoints that keeps 0 and 24 h and at least one timepoint between them, of which there are 126. For every design, every donor and every interior timepoint that the design leaves out, the donor's sample was placed on a path through the design's timepoints built from the other six donors, which gives 3087 placements. Here the sample that is placed takes no part in the preprocessing: genes were filtered and centred on the reference samples, which are the other six donors at the design's timepoints, and the donor in question was centred on its own samples at the design's timepoints, with the sample being placed left out of that mean. When the sample took part in all three steps, as a perturbed sample does in an analysis, the mean absolute error changed by at most 0.06 h at any gap and 0.04 h in any of the named designs (`results/calibration_preprocessing.csv`). Supplementary Table S20a groups the placements by the gap between the two reference timepoints on either side of the sample and Supplementary Table S20b gives five named designs by time window, with RAPToR staged on the same donors and timepoints and its genes chosen on the reference samples of each placement. The mean error was positive at every gap: a response that slows over time lies above the straight line between two timepoints, so a polyline places a sample late. Against the nearer timepoint, tclock cut the error by a third to a half at gaps of 4 to 6 h and gained nothing with the timepoints of the monocyte series (3.2 h for both).

**Shifts known by design.** A shift is a difference between two positions in one donor, and an error that both positions share cancels. To measure what remains, two-arm experiments were built from the same TNF arm. The control arm is the donor's sample at each nominal timepoint and the shifted arm is the same donor's sample taken a fixed number of hours earlier or later, entered under the nominal timepoint as a perturbed sample would be. The two samples are separate libraries, so their noise is their own, and timepoints were chosen so that no library serves in both arms. Five constructions were fixed before any was run: 2 h behind at 4, 8 and 12 h; 2 h ahead at 2, 6 and 10 h; 4 h behind at 6 and 12 h; 6 h behind at 12 and 24 h; and 6 h ahead at 6 and 18 h. Each was analysed as a real comparison, with the path through 0 h and the nominal timepoints (Supplementary Table S21). On the pooled reference the five shifts were returned at 62 to 75% of their size, each with the right sign in every donor and with $P = 0.016$, the floor for seven donors. On the control-only reference they were returned at 43 to 115%. The ten 95% intervals of tclock are intervals for the shift in reference position, and they did not reach the shift in elapsed time that had been built in. The interval is a statement about the mean, over donors, of the difference in reference position, and its width reflects how that difference varies between donors. The error of reading time off a polyline is common to the donors: it moves every donor's difference the same way and does not widen the interval. An interval in hours is therefore an interval for the shift in reference position, and this benchmark, not the interval, says how far that position is from time. RAPToR, on the same samples, returned them at 55 to 70% on the pooled reference, with intervals 1.4 to 4.5 times as wide, and at 40 to 92% on the control-only one; its intervals contained the built-in shift in one of five constructions on the pooled reference and in three of five on the control-only one. Unlike in the simulations of Section S3, where the pooled reference overstated a delay, here it understated a shift: the sizes of these shifts are close to the gaps of their paths, and a polyline through two timepoints compresses a difference that spans most of a segment.

**Ablation.** Most parts of the procedure are varied elsewhere in this supplement: the unit of replication (Supplementary Tables S4 and S15), the arms of the reference and the number of genes (Supplementary Table S3), the interpolation, the correlation, the input and the choice of genes, one at a time against RAPToR (Supplementary Table S17), the calibration of the screen (Supplementary Table S13) and direction against distance (Supplementary Table S10). Two parts are not, and Supplementary Table S22 removes each in turn, with everything else as in the primary analysis, on the twelve comparisons and on the five shifts known by design. In the first, a donor's samples are placed on a path built from every donor, its own included. In the second, expression is centred per gene and not within donor. Neither changed the sign of any of the seventeen estimates, and every shift known by design kept $P = 0.016$. Both changed sizes. Without holding the donor out, the estimate was smaller in ten of the twelve comparisons and in all five known shifts, which came back at 48 to 62% of their size against 62 to 75%. A donor's own two samples then sit in the reference profiles of their timepoint and both are drawn towards it, which shortens the difference between them. Without centring within donor, the known shifts came back at 39 to 70%, their intervals were 1.6 to 3.8 times as wide, and 62 of 84 pairs pointed in the direction of the shift against 79 of 84. Among the twelve comparisons one interval that excluded zero no longer did under each variant: GSK-J4 without holding out ($-2.30$ h; $-4.60$ to $+0.002$) and the RHOG knockout in CD8 cells without centring ($-4.92$ h; $-10.03$ to $+0.19$). No interval of either variant contained a known shift, so neither part is the source of the shortfall in size described above; each brings the estimate closer to the shift that was built in.

**An independent measurement of timing.** The benchmarks above test the estimates against sampling time. The natural next step is an independent read-out of timing, such as a time-resolved protein, imaging or functional measurement in both arms. For the interleukin-17A (IL-17A) comparison of Section S7 the source publication (Slowikowski et al. 2020) reports protein and functional assays of the response. We found none that follows TNF and TNF with IL-17A over time in matched samples, which is what the estimate of 1.33 h would be compared with, so a prospective experiment is where the sizes can be calibrated further.

### S3 Simulated experiments

**Trajectory and noise.** The trajectory is the mean profile of the three control donors at each of the five timepoints of the CD8 series of GSE266618, over the 6000 genes with the largest variance across those means. The state at any other time is the linear interpolation between the neighbouring timepoints, and a time before 0 h or after 240 h is set to 0 or 240 h. The per-gene standard deviation of the real control samples about their timepoint means sets the scale of two independent normal terms: a per-gene offset for each donor, shared by its samples, and per-gene noise for each sample.

**Timing.** A sample taken at $t$ hours is in the state of $t(1+\varepsilon)$ hours, with $\varepsilon \sim N(0, 0.03^2)$ drawn independently for every sample. The perturbed samples of donor $i$ are moved by a further $\delta_i \sim N(\delta, \tau^2)$ hours, the same at every timepoint, so the arms do not differ at 0 h. The first term is what makes two pairs from one donor differ. Without it they differ only through the per-gene noise, which moves a position by a fraction of an hour, and the intraclass correlation of the simulated paired differences was about 0.6 at $\tau = 1$ h with three donors (the coverage script run with `SAMPLE_PACE=0`), against at most 0.24 in the real data. With it, $\tau = 0$ gives a correlation of zero and an interval on three donor means as wide as the real one (Supplementary Table S4), and $\tau$ sets the correlation.

**Departure.** One vector with independent standard normal entries is drawn per experiment, centred across genes, scaled, and added to every perturbed sample. Its length over the 6000 simulated genes is the stated fraction of the distance the trajectory covers in 12 h on average, which is the length of the trajectory divided by 20.

**Analysis.** Every simulated experiment is centred per gene and within donor and analysed on held-out paths of 2000 genes, as the real data are, with pairs at 0 h left out of the estimates. The estimator does not return the simulated shift exactly (Supplementary Table S6), so the target that an interval is asked to cover is the mean of the estimator over the simulated experiments of its row. Supplementary Table S4 compares the $t$ interval on donor means with four intervals on pairs: Student $t$, percentile bootstrap, bias-corrected and accelerated bootstrap (Efron 1987) (2000 resamples each) and the interval that inverts the sign-flip test. The benchmark of Supplementary Table S10 has seven donors, so that the smallest attainable $P$ value is 0.016; its first case has $\tau = 0$ and the others $\tau = 1$ h. Supplementary Table S7 gives the recovery of a 12 h delay under six designs that differ in where their timepoints lie. In the case of a delay along an unsampled bend, samples are taken and the path is built at 0, 72, 168 and 240 h while the trajectory still turns at 24 h. All random number generators are seeded.

**Recovery at single timepoints.** Supplementary Table S6 gives the recovery of a simulated shift at each timepoint. On the pooled path a delay of 12 h was returned as 18.5 h at 24 and at 72 h, 10.8 h at 168 h and 6.9 h at 240 h. A pooled path runs through the mean of the two arms at each timepoint, so where the arms differ its timepoints lie between their states: control samples taken at 24 h were placed at 34.8 h and their delayed partners at 16.2 h. A path also ends at its last timepoint, so a sample beyond it can only be placed at the end, and differences there shrink under either reference. A quarter to a half of all samples were placed exactly on a reference timepoint, more when the timepoints were few, because a polyline draws placements to its vertices.

**Mixed models.** The experiments of Supplementary Table S4 were generated again from the same seeds, and the positions of each were also analysed with two linear mixed models, fitted by restricted maximum likelihood with lme4 (Bates et al. 2015) and tested with lmerTest (Kuznetsova et al. 2017) (R 4.6.2, lme4 2.1.0, lmerTest 3.2.1, pbkrtest 0.5.5). In the notation of lme4 the first is `position ~ arm * timepoint + (1 | donor)`, a random intercept for the donor, and the second adds `(0 + arm | donor)`, an effect of the perturbation that differs between donors. The arm was coded $\pm\frac{1}{2}$ and the timepoint by sum-to-zero contrasts, so that the coefficient of the arm is the mean paired difference; in the first model it equalled the estimate of tclock to within $10^{-12}$ h in every experiment. Intervals and tests for that coefficient used the degrees of freedom of Satterthwaite and, for the second model, also those of Kenward and Roger. A fit is counted as singular when lme4 reports a variance component at the boundary (Supplementary Table S15).

**A second trajectory.** The simulation was rebuilt from the untreated monocytes of GSE165998: the mean profile of the seven donors at 0, 2, 10 and 24 h over the 6000 genes with the largest variance across those means, with offsets, noise, pace and preprocessing exactly as above. The mean shift was $-2$ h or none, the spread $\tau$ of the donors’ own shifts was 0 to 2 h, and there were three or six donors and 400 experiments per row (Supplementary Table S16a). Recovery was measured with seven donors, as in the real series, $\tau = 0.5$ h and shifts of 1, 2 and 4 h, with 300 experiments per row (Supplementary Table S16b).

### S4 Departure from the path

**What is projected out.** The path is a polyline in gene space and its points are centred and scaled, so a movement along it changes a sample in a direction that depends on where the sample is. Removing only the local tangent would leave a shared component whenever the path is curved. We therefore remove the whole linear span of the path, found from the singular value decomposition of its points. With samples centred within donor and a pooled, balanced reference, the span has $T - 1$ dimensions.

**Why the direction test uses the pooled reference.** Let $\bar{\mathbf{c}}_t$ and $\bar{\mathbf{p}}_t$ be the mean control and perturbed profiles at timepoint $t$ after centring within donor. Centring makes $\sum_t (\bar{\mathbf{c}}_t + \bar{\mathbf{p}}_t) = \mathbf{0}$, so the mean difference between the arms is $T^{-1} \sum_t (\bar{\mathbf{p}}_t - \bar{\mathbf{c}}_t) = -2T^{-1} \sum_t \bar{\mathbf{c}}_t$, a combination of the control profiles. A path through the control profiles therefore contains the mean arm difference in its span, and projecting out the span removes exactly the component the donors share. The same holds for a path built from the other donors and their mean arm difference: in all twelve comparisons the share of that difference inside the span of the control-only path was 1.00 for every held-out donor, against 0.03 to 0.50 for the pooled path (`results/reference_span.csv` in the repository). The same identity is why the distance of a perturbed sample from a control-only path exceeds that of its control: the control arm is centred on the path and the perturbed arm is displaced from it by the arm difference.

**Comparing donors gene by gene.** The path used for a donor is built from the other donors and keeps the 2000 genes that vary most across its own timepoint means, so the paths of two donors keep overlapping but different genes. A donor’s direction $\mathbf{u}_i$ is therefore written into the space of all genes of the comparison, with zeros for the genes its path does not keep, and scaled to unit length again, before the cosines between donors are taken. Every agreement value in this paper is computed in that common space, and the package returns the vectors in it (`deviation_vectors` with `all_genes=True`). A unit test builds folds that keep different genes and fails if the vectors are compared by row position.

**What the direction test detects.** The test asks whether donors share a difference that the path cannot express. A departure is one source of such a difference. A delay is another when the trajectory bends between two sampled timepoints, because a delayed sample then lies off the polyline through the sampled timepoints, in the same direction in every donor. In simulation, a 12 h delay along a bend that the design did not sample was significant in 99% of experiments, with a mean agreement of 0.04 (Supplementary Table S10). The shifts in time known by design of Section S2 show the same in real data: they hold a shift in time and nothing else, their agreement was 0.05 to 0.07, and three of the five were significant (Supplementary Table S21). The test therefore shows that donors share a difference outside the sampled path, and sampling the bend is what separates a departure from a shift along it. In the twelve comparisons $A$ was 0.25 to 0.89 and in the eight added ones 0.05 to 0.66 (Supplementary Tables S11 and S19), against 0.05 to 0.07 for a shift in time alone in the fibroblast series. $A$ has no scale that carries from one series to another, because it grows with the number of pairs averaged per donor and falls with the noise of a sample, so the values for the built-in shifts describe the fibroblast series and are not a threshold for another.

**Share along the path.** For the mean difference $\bar{\mathbf{v}}$ over all pairs, $\|\mathbf{B}^\top \bar{\mathbf{v}}\|^2 / \|\bar{\mathbf{v}}\|^2$ is the share of its squared length inside the span. A direction unrelated to a path that spans $k$ of $G-1$ dimensions has an expected share of $k/(G-1)$. We report the ratio of the two as a description (Supplementary Table S11). It is diluted by noise, which lies almost entirely outside the span, and it did not track the size of the shift, so we do not interpret it further.

### S5 Other methods

**RAPToR.** RAPToR 1.2.1 (Bulteau and Francesconi 2022) (R 4.5.3, mgcv 1.9.4) was run on the input its documentation asks for: the counts per million of the genes that tclock keeps, quantile-normalised and transformed by $\log(x+1)$, with no gene centred, because RAPToR compares the levels of genes within a sample. For each donor or replicate it received the same reference samples as tclock: those of every other unit, with both arms pooled or with the control arm alone. As its documentation describes, the reference samples were reduced to principal components, each component was fitted against time with a spline, and the fit was interpolated. Its documentation leaves the settings to the user, and those used here are choices made for this benchmark: the components that hold 99% of the variance, the cut-off of its worked example; a cubic regression spline with as many knots as there are timepoints; and 801 equally spaced times, the number of points on the path of tclock. The same settings were used for every series and were not tuned by hand, as a user of RAPToR might do for a single reference. The samples of the unit left out were staged by their Spearman correlation with the interpolated profiles over all genes. RAPToR returns an age for each sample, and these ages were paired within unit and passed to the estimator of Section S2 in place of the positions of tclock (Supplementary Table S17a). For the samples of known time the reference was interpolated from the control samples of the other units without the timepoint of the sample (Supplementary Tables S18 and S20b).

The two procedures differ in four things: the input (RAPToR's, or the matrix of tclock, centred per gene and within donor), the interpolation (a spline on principal components, or a polyline through the timepoint means), the correlation (Spearman or Pearson) and the genes (all, or the 2000 that vary most over the reference). To see which of them moves an estimate, every sample was staged under each of the sixteen combinations on the pooled reference (`results/raptor_components.csv` in the repository), and Supplementary Table S17b gives the shift when one choice at a time is changed from RAPToR's to that of tclock. Replacing the spline by a polyline, with RAPToR's own input, correlation and genes, moved the estimates of the CAR T-cell, motor neuron and monocyte comparisons from 0.05 to 0.9 of ours to 0.5 to 1.4 of ours. The input, the correlation and the gene set each moved them by less, with two exceptions that the table shows: the input for oleic acid and for NICD3.

**cellAlign.** cellAlign was run on the 500 genes with the largest variance across the samples of both arms, with the known sampling time scaled to $[0,1]$ as pseudotime, 200 interpolation points, a window of 0.1 and global alignment. The control arm was the reference and the perturbed arm the query. The offset is the mean, over the matched points of the alignment, of the reference time minus the query time, so that a negative value means that perturbed samples were matched to earlier control states. For the null, each control donor was the query and the remaining control donors the reference (Supplementary Fig. S2; Supplementary Table S12).

**Genes2Genes.** Genes2Genes was run on the same genes and pseudotime with 15 bins, the control arm as reference and the perturbed arm as query, for the RHOG knockout in CD8 cells and the three knockouts of GSE272885. In all four it matched every bin of the perturbed arm to the same bin of the control arm (Supplementary Table S12c).

### S6 Pooled screen

**Profiles and calibration.** Cells of GSE263761 were assigned to a guide when the guide had at least three unique molecular identifiers (UMIs) and at least three times the UMIs of the next guide. The profile of a knockout in a lane is the sum of the counts of its cells, converted to $\log_2(\mathrm{CPM}+1)$ and centred per gene within the lane. For each lane the path was built from the non-targeting cells of the other lanes, with gene centring. The non-targeting cells of the lane were split at random into two halves that share no cell, and each half was resampled without replacement into groups of 10, 15, 20, 30, 50, 75, 100 and 150 cells, with no group larger than half the cells of its half. From the groups of the first half, the mean and the logarithm of the standard deviation of position and of residual were fitted as quadratics in $\log_{10}$ of group size. A knockout placed in a lane (at least ten cells) received a $z$ value against the fitted values at its own number of cells; knockouts placed in at least four lanes were scored by $Z = \sqrt{L}\bar{z}$.

**Null distribution and what was checked.** The groups of the second half took no part in fitting the calibration. They are not independent of the rest of the lane in every step: all profiles of a lane, these groups included, are centred per gene on the mean of the lane's profiles before they are placed. The null distribution of a knockout's $Z$ was drawn from them for that knockout's own lanes and numbers of cells, and false discovery rates were computed by the method of Benjamini and Hochberg (1995). To check the error rates, groups of the second half were scored as if they were knockouts, in 500 mock screens of 134 knockouts each with the lanes and cell numbers of the real ones; the groups that gave the null and the groups that were scored shared no group. $P \leq 0.05$ was returned for 4.2% of mock knockouts by position and 4.3% by residual, and $P \leq 0.01$ for 0.8% and 1.0%. At a false discovery rate of 0.1 a mock screen gave 0.10 discoveries on average by position and 0.15 by residual, with any discovery in 8% and 12% of screens. The real screen gave 13 and 25. The scope of this check is one lane at a time: the groups that give the null and the groups that are scored are drawn from the same held-out cells of a lane, so the check does not cover variation between lanes that the calibration of a lane has not seen. We therefore present the scores as a ranking, validated against the results of the original study, and give the false discovery rates as description.

**Results.** Without calibration the position of a knockout depended on its number of cells: the 134 knockouts were 7.8 h behind the control pool of their lane on average, 95.5% of them behind, and control groups of 10 to 150 cells were themselves placed 7.1 to 10.7 h earlier than the pool they were drawn from (Supplementary Fig. S3a). After calibration 43% were behind. The screen has three timepoints and about a third of the knockout profiles (35%) were placed at an end of the path, so the scores are used to rank the knockouts, and a screen sampled more densely is the extension towards hours. Supplementary Table S13 gives the knockouts at each end of the position score and Supplementary Table S14 the comparison with the results of the original study, taken from its supplementary table S5.

### S7 Series added by a rule fixed in advance

**The rule.** The twelve comparisons of the primary analysis come from series that were at hand while the method was built. To add comparisons that were not chosen by their results, the sample sheets of 807 GEO series (human, RNA sequencing, 30 to 300 samples) were read automatically for their design; 568 could be parsed and 28 showed donors, timepoints and arms. A series was taken when at least six donors each gave a perturbed and a control sample at three or more common timepoints of a time course with four or more. The file `results/added_series_rule.csv` in the repository gives the outcome for each of the 28. Nine met the rule. Three are in the primary analysis (GSE165998, GSE231458 and GSE168126). One, GSE205677, is a circadian time course, on which a position is not unique because the path returns on itself, and was set aside for that reason before it was run. The other five are analysed here. Two of them, GSE210223 and GSE299837, write their timepoints as text, were missed by the automated count, and were found when the 28 sheets were read again by hand after the first three had been run; their comparison was fixed before they were run, like the others.

**Series and comparisons.** Each perturbed arm was compared with the control its authors gave it, the comparisons were written down before any was run, and all settings are those of the primary analysis. GSE129486 (Slowikowski et al. 2020): synovial fibroblasts of seven patients, TNF with IL-17A at 1 or at 10 ng/mL against TNF alone, at 2, 4, 6, 8, 10, 12, 18 and 24 h, with the unstimulated 0 h sample of each donor as the start of every arm (file `GSE129486_rnaseq-data-1_gene-counts.tsv.gz`; $m = 7$; 16 796 and 16 780 genes). The two doses share the TNF arm and are one experiment. GSE146532 (Veerati et al. 2020): bronchial epithelial cells of fifteen subjects, rhinovirus 1A against mock infection at 24, 48, 72 and 96 h (`GSE146532_genecounts.csv.gz`, deposited as $\log_2$ normalised counts and returned to the count scale; $m = 15$; 16 321 genes). GSE327348 (Wagner et al. 2026): monocyte-derived macrophages of six donors at 0, 2, 4, 6 and 24 h, with three comparisons, the sphingomyelin d18:1/14:0 (SM14) against its vehicle, lipopolysaccharide (LPS) against untreated cells, and vehicle against untreated cells (`GSE327348_hMDM_SM14_time_course_counts.csv.gz`; $m = 6$; 13 271 to 14 190 genes). GSE210223 (Kato et al. 2022) and GSE299837 (Dang et al. 2025): well-differentiated bronchial epithelial cultures of fourteen and of nine further donors, SARS-CoV-2 against mock inoculation at 1, 3, 7 and 14 days (`GSE210223_select_14codes_grch38gc37hG_geneCount.txt.gz` and `GSE299837_b2_9codes_grch38gc37hG_geneCount.txt.gz`; $m = 14$ and 9; 17 613 and 17 525 genes). The second record also holds the fourteen donors of the first; only its nine new donors were used, so the two comparisons share no donor.

**Results.** Supplementary Table S19 gives all eight. With IL-17A at 10 ng/mL the projected position of the fibroblasts was 1.33 h ahead of TNF alone on the pooled reference (0.58 to 2.09 h; nominal $P = 0.016$, the floor for seven donors and not adjusted for the eight comparisons) and 1.23 h ahead on the control-only reference; RAPToR’s ages gave $+1.78$ h on the pooled reference and $+0.45$ h on the control-only one. At 1 ng/mL the estimate was $+0.37$ h with an interval that includes zero. At both doses the donors also agreed in a direction outside the path ($A = 0.65$ and 0.48; $P = 0.016$), so a shift in timing may explain only part of the response to IL-17A. The two doses share the TNF arm, so they are not independent, and with an imprecise estimate at the lower dose the results do not establish a dose–response relation. A larger response at the higher dose can be a change in the amplitude or the state of the response and does not by itself establish a larger shift in time. The control arm of this series followed its sampling times closely (rank correlation 0.98; 96% of held-out samples between their neighbours).

The other six comparisons set a stimulus against unstimulated cells. Rhinovirus gave $+16.8$ h on the pooled reference and $-3.8$ h on the control-only one. The macrophage comparisons gave $+3.8$, $+5.2$ and $+2.6$ h on the pooled reference and $-3.1$, $-2.0$ and $-0.7$ h on the control-only one, and their control arms did not follow their sampling times (rank correlation 0.63 for the vehicle and 0.02 for untreated cells). SARS-CoV-2 gave $+0.79$ days in the first set of donors and $-0.83$ days in the second on the pooled reference, and $+3.00$ and $-0.04$ days on the control-only one. These six mark the scope of the method and are not read as shifts in timing. When one arm responds to a stimulus and the other rests, the pooled path runs from the resting state towards the response, and a position on it measures how far a sample has responded, which is not a time. The same series give the direction test its largest values among the added comparisons (0.41 to 0.66 for the infections and lipopolysaccharide).

**When a shift can be read.** These series suggest two conditions, which the primary comparisons with an interval that excludes zero meet: the control arm itself moves along the time course, so that its positions follow its sampling times, and the estimate keeps its sign under both references.

### S8 A series examined and not included

GSE210498 (Antón-García et al. 2023) is a time course of an epithelial–mesenchymal transition in MCF10A cells with two JUNB-knockout clones and two wild-type clones. A knockout clone has no matched control and can only be compared with a different clone. Placed by the same procedure, knockout clones differed from wild-type clones by $-18.1$ h on average over 6, 24 and 72 h (range $-37.7$ to $+6.7$ h), and the two wild-type clones differed from each other by $-11.2$ h (mean absolute difference 18.0 h). The difference between genotypes is no larger than the difference between clones of one genotype, so the series cannot be analysed as a paired design and is not among the twelve comparisons. It does not show donors in its sample sheet and was not among the 28 series of Section S7.

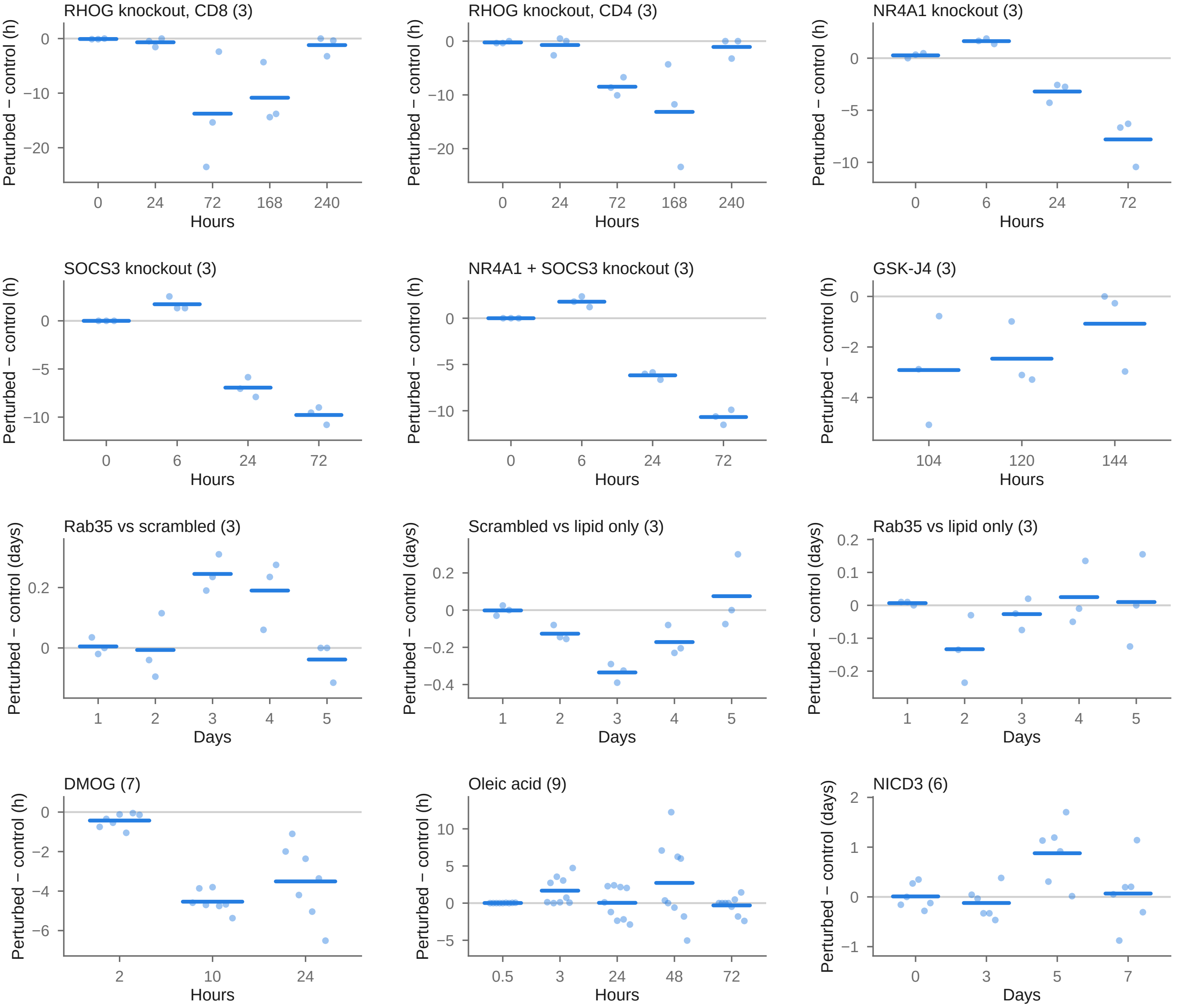


**Figure S1.** The paired difference at every timepoint. Each point is one donor or replicate, perturbed minus control; the bar is the mean. Time is in hours or days as in the original study.

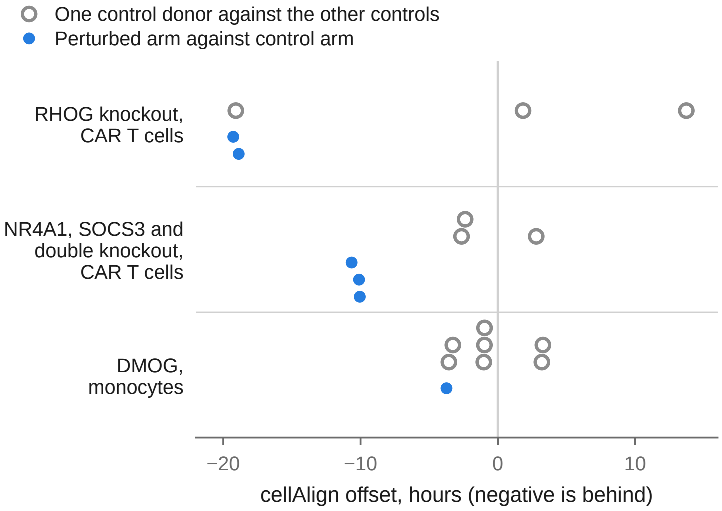



**Figure S2.** Trajectory alignment with cellAlign. Offsets for six comparisons, perturbed arm against control arm (filled), and for each control donor or replicate aligned against the other controls of its study (open). The control donors differ from one another by as much as the perturbed arm differs from the control arm in two of the three studies. Values are in Supplementary Table S12.

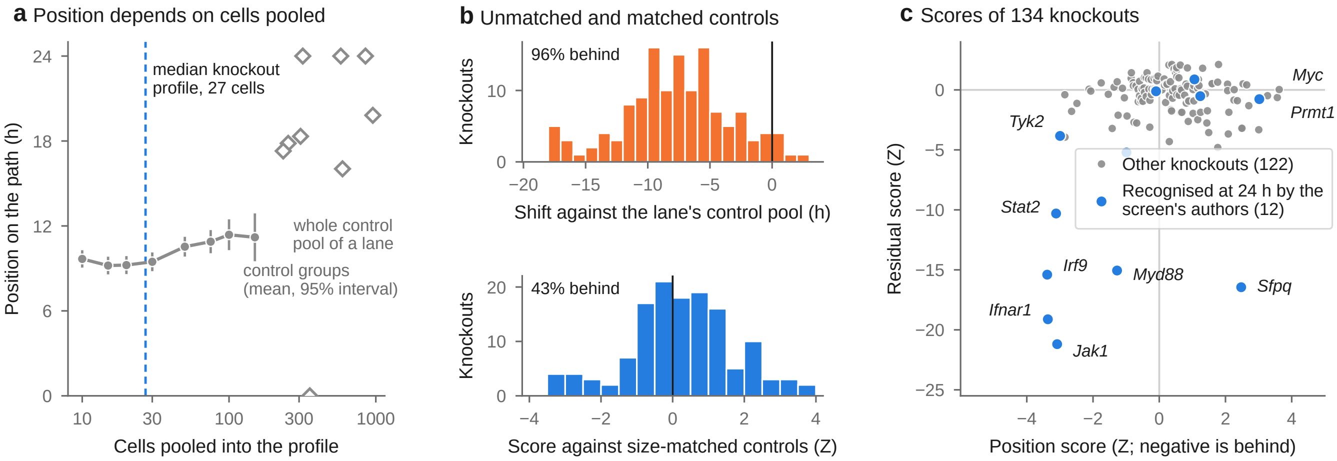



**Figure S3.** The pooled CRISPR screen in macrophages. (**a**) Position of control profiles against the number of cells pooled into them: resampled control groups (mean and its 95% interval) and the whole control pool of each of the nine lanes. (**b**) The 134 knockouts compared with the control pool of their lane (top) and scored against control groups of their own size (bottom). (**c**) Position and residual scores; the twelve knockouts that the original study recognised from their transcriptomes at 24 h are in blue. Scores are a ranking; Section S6 gives what was checked.

**Table S1.** The twelve comparisons: the deposited file used, design and filtering. Reference times are the timepoints through which the path runs and paired times those at which both arms were sampled. $m$ is the number of samples in which a feature had to exceed one count per million. Features are transcripts for GSE272885 and genes otherwise. DMOG, dimethyloxalylglycine; NICD3, NOTCH3 intracellular domain; siRNA, small interfering RNA.

| Comparison | Series | Supplementary file used | Samples | Units | Reference times | Paired times | $m$ | Features |
|---|---|---|---|---|---|---|---|---|
| RHOG knockout, CD8 | GSE266618 | GSE266618_counts.csv.gz | 30 | 3 | 0, 24, 72, 168, 240 h | 0, 24, 72, 168, 240 h | 3 | 15,792 |
| RHOG knockout, CD4 | GSE266618 | GSE266618_counts.csv.gz | 30 | 3 | 0, 24, 72, 168, 240 h | 0, 24, 72, 168, 240 h | 3 | 15,861 |
| NR4A1 knockout | GSE272885 | GSE272885_02a_dkotrna_txcounts.txt.gz | 24 | 3 | 0, 6, 24, 72 h | 0, 6, 24, 72 h | 6 | 46,739 |
| SOCS3 knockout | GSE272885 | GSE272885_02a_dkotrna_txcounts.txt.gz | 24 | 3 | 0, 6, 24, 72 h | 0, 6, 24, 72 h | 6 | 47,105 |
| NR4A1 + SOCS3 knockout | GSE272885 | GSE272885_02a_dkotrna_txcounts.txt.gz | 24 | 3 | 0, 6, 24, 72 h | 0, 6, 24, 72 h | 6 | 46,045 |
| GSK-J4 | GSE305767 | GSE305767_allSample_raw_counts.txt.gz | 21 | 3 | 96, 104, 120, 144 h | 104, 120, 144 h | 6 | 15,953 |
| Rab35 vs scrambled siRNA | GSE209876 | GSE209876_RAW.tar | 30 | 3 | 1, 2, 3, 4, 5 d | 1, 2, 3, 4, 5 d | 9 | 12,793 |
| Scrambled siRNA vs lipid only | GSE209876 | GSE209876_RAW.tar | 30 | 3 | 1, 2, 3, 4, 5 d | 1, 2, 3, 4, 5 d | 9 | 12,712 |
| Rab35 siRNA vs lipid only | GSE209876 | GSE209876_RAW.tar | 30 | 3 | 1, 2, 3, 4, 5 d | 1, 2, 3, 4, 5 d | 9 | 12,769 |
| DMOG | GSE165998 | GSE165998_Raw_counts_matrix.txt.gz | 49 | 7 | 0, 2, 10, 24 h | 2, 10, 24 h | 7 | 14,803 |
| Oleic acid | GSE231458 | GSE231458_all_samples.fragments_per_gene.txt.gz | 90 | 9 | 0.5, 3, 24, 48, 72 h | 0.5, 3, 24, 48, 72 h | 9 | 14,722 |
| NICD3 | GSE168126 | GSE168126_Raw_counts_matrix.txt.gz | 48 | 6 | 0, 3, 5, 7 d | 0, 3, 5, 7 d | 6 | 14,307 |

**Table S2.** Primary estimates. Pooled held-out reference, every paired timepoint, 2000 genes, the donor or replicate as the unit. Pairs is the number of pairs with the sign of the estimate out of all pairs. The interval is a Student $t$ interval on the means of the units and is model-based. The two-sided sign-flip $P$ value is exact under exchangeable arms, refers to its own comparison without adjustment across comparisons, and cannot be smaller than the floor.

| Comparison | Unit | Shift [95% interval] | % of span | Pairs | Units | Exact $P$ | Floor |
|---|---|---|---|---|---|---|---|
| RHOG knockout, CD8 | h | −5.31 [−9.89, −0.74] | −2.2 | 12/15 | 3 | 0.25 | 0.25 |
| RHOG knockout, CD4 | h | −4.74 [−8.30, −1.18] | −2.0 | 10/15 | 3 | 0.25 | 0.25 |
| NR4A1 knockout | h | −2.27 [−3.74, −0.81] | −3.2 | 6/12 | 3 | 0.25 | 0.25 |
| SOCS3 knockout | h | −3.75 [−5.04, −2.45] | −5.2 | 6/12 | 3 | 0.25 | 0.25 |
| NR4A1 + SOCS3 knockout | h | −3.77 [−3.92, −3.61] | −5.2 | 6/12 | 3 | 0.25 | 0.25 |
| GSK-J4 | h | −2.15 [−4.10, −0.21] | −4.5 | 8/9 | 3 | 0.25 | 0.25 |
| Rab35 vs scrambled siRNA | d | +0.08 [−0.01, +0.17] | +2.0 | 8/15 | 3 | 0.25 | 0.25 |
| Scrambled siRNA vs lipid only | d | −0.11 [−0.20, −0.02] | −2.8 | 11/15 | 3 | 0.25 | 0.25 |
| Rab35 siRNA vs lipid only | d | −0.02 [−0.20, +0.15] | −0.6 | 8/15 | 3 | 0.50 | 0.25 |
| DMOG | h | −2.83 [−3.57, −2.08] | −11.8 | 21/21 | 7 | 0.016 | 0.016 |
| Oleic acid | h | +0.83 [−0.33, +1.99] | +1.2 | 23/45 | 9 | 0.15 | 0.0039 |
| Oleic acid, ten donors | h | +0.42 [−0.79, +1.64] | +0.6 | 24/49 | 10 | 0.46 | 0.0020 |
| NICD3 | d | +0.21 [−0.05, +0.47] | +3.0 | 14/24 | 6 | 0.12 | 0.031 |

**Table S3.** Estimates under each choice of analysis, as shift [95% interval] with the donor or replicate as the unit, in hours (h) or days (d). After baseline leaves out pairs at a timepoint sampled before the stimulus; later timepoints are 72 and 168 h for GSE266618 and 24 and 72 h for GSE272885. The last row adds the donor that the count matrix of GSE231458 holds and its GEO record does not list. Results on the control-only reference are sensitivity estimates.

| Comparison | Primary | After baseline | Later timepoints | Control-only reference | 200 genes | 500 genes | 5000 genes |
|---|---|---|---|---|---|---|---|
| RHOG knockout, CD8 (h) | −5.31 [−9.89, −0.74] | −6.62 [−12.30, −0.94] | −12.30 [−21.41, −3.19] | −5.42 [−7.12, −3.71] | −4.01 [−7.05, −0.96] | −5.18 [−9.93, −0.43] | −4.86 [−8.33, −1.40] |
| RHOG knockout, CD4 (h) | −4.74 [−8.30, −1.18] | −5.86 [−10.41, −1.31] | −10.82 [−21.48, −0.16] | −4.17 [−6.15, −2.19] | −4.85 [−9.29, −0.40] | −4.80 [−7.92, −1.68] | −4.47 [−8.05, −0.89] |
| NR4A1 knockout (h) | −2.27 [−3.74, −0.81] | −3.12 [−5.13, −1.12] | −5.50 [−8.18, −2.82] | −2.02 [−4.19, +0.16] | −3.63 [−5.21, −2.05] | −3.38 [−5.43, −1.32] | −1.64 [−2.90, −0.38] |
| SOCS3 knockout (h) | −3.75 [−5.04, −2.45] | −5.00 [−6.73, −3.27] | −8.36 [−10.75, −5.97] | −3.60 [−4.19, −3.00] | −4.49 [−5.85, −3.12] | −4.36 [−4.95, −3.77] | −3.20 [−3.95, −2.45] |
| NR4A1 + SOCS3 knockout (h) | −3.77 [−3.92, −3.61] | −5.02 [−5.23, −4.82] | −8.43 [−8.99, −7.86] | −3.97 [−4.64, −3.30] | −5.41 [−6.40, −4.42] | −5.05 [−5.80, −4.31] | −3.33 [−3.52, −3.14] |
| GSK-J4 (h) | −2.15 [−4.10, −0.21] | – | – | −2.97 [−5.01, −0.92] | −2.13 [−5.80, +1.54] | −2.31 [−5.12, +0.49] | −1.91 [−3.57, −0.26] |
| Rab35 vs scrambled siRNA (d) | +0.08 [−0.01, +0.17] | – | – | +0.08 [−0.11, +0.27] | +0.12 [−0.01, +0.25] | +0.11 [+0.01, +0.20] | +0.06 [−0.00, +0.13] |
| Scrambled siRNA vs lipid only (d) | −0.11 [−0.20, −0.02] | – | – | −0.07 [−0.14, +0.01] | −0.23 [−0.30, −0.16] | −0.16 [−0.22, −0.10] | −0.09 [−0.13, −0.05] |
| Rab35 siRNA vs lipid only (d) | −0.02 [−0.20, +0.15] | – | – | −0.02 [−0.24, +0.20] | −0.10 [−0.26, +0.07] | −0.05 [−0.20, +0.11] | −0.04 [−0.21, +0.13] |
| DMOG (h) | −2.83 [−3.57, −2.08] | – | – | −1.59 [−2.40, −0.77] | −2.45 [−3.18, −1.72] | −2.76 [−3.37, −2.15] | −2.92 [−3.79, −2.05] |
| Oleic acid (h) | +0.83 [−0.33, +1.99] | – | – | +0.79 [−0.42, +2.00] | +0.65 [−0.63, +1.93] | +0.63 [−0.72, +1.99] | +0.95 [−0.11, +2.01] |
| Oleic acid, ten donors (h) | +0.42 [−0.79, +1.64] | – | – | +0.40 [−0.92, +1.72] | +0.16 [−1.48, +1.79] | +0.28 [−1.17, +1.74] | +0.59 [−0.62, +1.81] |
| NICD3 (d) | +0.21 [−0.05, +0.47] | +0.27 [−0.08, +0.63] | – | +0.26 [+0.02, +0.50] | +0.40 [+0.22, +0.59] | +0.31 [+0.07, +0.55] | +0.17 [−0.13, +0.46] |

**Table S4.** Coverage and false positives in simulated experiments, against the spread $\tau$ of the donors’ own shifts. ICC is the mean estimated intraclass correlation of the paired differences. Target is the mean of the estimator, which the intervals are asked to cover. Intervals: Student $t$ on donor means; and, taking the pairs as independent, Student $t$, percentile bootstrap, bias-corrected and accelerated (BCa) bootstrap, and the interval that inverts the sign-flip test. The last two columns give how often the exact sign-flip test returned $P \leq 0.05$. 400 simulated experiments per row.

| Shift, donors | $\tau$ (h) | ICC | Target (h) | Coverage of the 95% interval | | | | | Mean width (h) | | Sign-flip $P \leq 0.05$ | |
|---|---|---|---|---|---|---|---|---|---|---|---|---|
| | | | | Donor, $t$ | Pair, $t$ | Pair, perc. | Pair, BCa | Pair, inv. | Donor | Pair | Donor | Pair |
| −12 h, 3 donors | 0 | −0.01 | −13.75 | 0.958 | 0.993 | 0.975 | 0.985 | 0.993 | 11.55 | 9.38 | 0.000 | 1.000 |
| | 1 | 0.06 | −13.66 | 0.963 | 0.993 | 0.990 | 0.990 | 0.993 | 13.26 | 9.29 | 0.000 | 1.000 |
| | 2 | 0.16 | −13.61 | 0.958 | 0.985 | 0.953 | 0.953 | 0.990 | 16.26 | 9.50 | 0.000 | 1.000 |
| | 3 | 0.27 | −13.55 | 0.960 | 0.948 | 0.900 | 0.900 | 0.940 | 20.23 | 9.86 | 0.000 | 1.000 |
| | 4 | 0.36 | −13.46 | 0.950 | 0.895 | 0.833 | 0.845 | 0.895 | 24.58 | 10.30 | 0.000 | 0.998 |
| | 6 | 0.51 | −13.31 | 0.960 | 0.797 | 0.725 | 0.730 | 0.797 | 33.27 | 11.42 | 0.000 | 0.978 |
| | 10 | 0.66 | −13.11 | 0.925 | 0.682 | 0.603 | 0.623 | 0.680 | 48.07 | 13.80 | 0.000 | 0.840 |
| −12 h, 6 donors | 0 | 0.00 | −13.22 | 0.965 | 0.998 | 0.993 | 0.988 | 0.998 | 5.09 | 6.11 | 1.000 | 1.000 |
| | 1 | 0.05 | −13.19 | 0.978 | 0.995 | 0.995 | 0.988 | 0.995 | 5.67 | 6.12 | 1.000 | 1.000 |
| | 2 | 0.17 | −13.22 | 0.960 | 0.983 | 0.970 | 0.960 | 0.980 | 6.96 | 6.28 | 1.000 | 1.000 |
| | 3 | 0.30 | −13.23 | 0.963 | 0.932 | 0.920 | 0.915 | 0.930 | 8.71 | 6.56 | 0.995 | 1.000 |
| | 4 | 0.41 | −13.24 | 0.943 | 0.892 | 0.853 | 0.865 | 0.887 | 10.64 | 6.93 | 0.973 | 1.000 |
| | 6 | 0.58 | −13.27 | 0.938 | 0.792 | 0.760 | 0.780 | 0.797 | 14.54 | 7.82 | 0.820 | 1.000 |
| | 10 | 0.73 | −13.37 | 0.935 | 0.708 | 0.665 | 0.680 | 0.710 | 21.44 | 9.77 | 0.465 | 0.980 |
| 0 h, 3 donors | 0 | −0.01 | −0.08 | 0.938 | 0.950 | 0.870 | 0.848 | 0.935 | 10.73 | 6.07 | 0.000 | 0.058 |
| | 1 | 0.04 | −0.04 | 0.945 | 0.932 | 0.877 | 0.843 | 0.925 | 11.47 | 6.02 | 0.000 | 0.072 |
| | 2 | 0.12 | −0.08 | 0.953 | 0.915 | 0.840 | 0.810 | 0.900 | 13.61 | 6.27 | 0.000 | 0.100 |
| | 3 | 0.20 | −0.14 | 0.953 | 0.875 | 0.795 | 0.780 | 0.863 | 16.34 | 6.66 | 0.000 | 0.145 |
| | 4 | 0.28 | −0.20 | 0.958 | 0.820 | 0.752 | 0.743 | 0.802 | 19.37 | 7.14 | 0.000 | 0.175 |
| | 6 | 0.41 | −0.40 | 0.968 | 0.740 | 0.665 | 0.670 | 0.733 | 25.99 | 8.35 | 0.000 | 0.242 |
| | 10 | 0.58 | −0.86 | 0.958 | 0.650 | 0.583 | 0.570 | 0.645 | 40.54 | 11.35 | 0.000 | 0.328 |
| 0 h, 6 donors | 0 | 0.00 | −0.03 | 0.958 | 0.930 | 0.902 | 0.877 | 0.922 | 4.60 | 3.84 | 0.030 | 0.072 |
| | 1 | 0.03 | −0.03 | 0.958 | 0.950 | 0.927 | 0.895 | 0.945 | 4.97 | 3.92 | 0.028 | 0.058 |
| | 2 | 0.11 | −0.09 | 0.958 | 0.927 | 0.880 | 0.853 | 0.927 | 5.78 | 4.11 | 0.028 | 0.085 |
| | 3 | 0.21 | −0.17 | 0.953 | 0.885 | 0.848 | 0.823 | 0.882 | 6.95 | 4.40 | 0.030 | 0.120 |
| | 4 | 0.30 | −0.27 | 0.945 | 0.828 | 0.777 | 0.777 | 0.823 | 8.31 | 4.79 | 0.030 | 0.190 |
| | 6 | 0.46 | −0.50 | 0.940 | 0.740 | 0.693 | 0.688 | 0.735 | 11.36 | 5.73 | 0.040 | 0.265 |
| | 10 | 0.65 | −1.03 | 0.948 | 0.665 | 0.627 | 0.632 | 0.662 | 18.01 | 8.07 | 0.045 | 0.343 |

**Table S5.** Correlation of paired differences within a donor in the three experiments with at least six donors, and the width of the 95% interval on the shift with the pair and with the donor as the unit (hours for DMOG and oleic acid, days for NICD3).

| Comparison | Donors | Pairs | ICC | Permutation $P$ | Width, pairs as units | Width, donor as unit |
|---|---|---|---|---|---|---|
| DMOG | 7 | 21 | +0.24 | 0.035 | 1.91 | 1.50 |
| Oleic acid | 9 | 45 | +0.11 | 0.090 | 1.76 | 2.32 |
| NICD3 | 6 | 24 | −0.01 | 0.48 | 0.52 | 0.51 |

**Table S6.** Recovery of a simulated shift at each timepoint, as mean estimate in hours (share of the simulated shift), for a path built from both arms and for one built from the control arm alone. Three donors, five timepoints, 300 simulated experiments per row. The last column is the share of samples placed exactly on a reference timepoint.

| Reference | True shift (h) | At 24 h | At 72 h | At 168 h | At 240 h | All four | On a timepoint |
|---|---|---|---|---|---|---|---|
| Both arms pooled | −3 | −4.4 (146%) | −4.1 (136%) | −2.9 (98%) | −1.6 (54%) | −3.3 (109%) | 27% |
| | −6 | −8.8 (147%) | −9.0 (151%) | −5.6 (94%) | −3.3 (54%) | −6.7 (112%) | 26% |
| | −12 | −18.5 (154%) | −18.4 (154%) | −10.8 (90%) | −6.9 (57%) | −13.7 (114%) | 25% |
| | −24 | −44.6 (186%) | −32.0 (133%) | −21.6 (90%) | −14.7 (61%) | −28.2 (118%) | 21% |
| | −48 | −52.3 (109%) | −55.2 (115%) | −43.0 (90%) | −30.1 (63%) | −45.1 (94%) | 24% |
| Control arm only | −3 | −4.4 (146%) | −3.0 (102%) | −3.0 (101%) | −1.7 (58%) | −3.0 (102%) | 24% |
| | −6 | −7.5 (125%) | −6.1 (101%) | −6.1 (102%) | −3.8 (63%) | −5.9 (98%) | 23% |
| | −12 | −13.7 (114%) | −11.9 (100%) | −12.4 (103%) | −8.8 (73%) | −11.7 (98%) | 23% |
| | −24 | −25.9 (108%) | −23.3 (97%) | −24.9 (104%) | −20.3 (84%) | −23.6 (98%) | 29% |
| | −48 | −26.1 (54%) | −45.4 (95%) | −49.0 (102%) | −43.3 (90%) | −41.0 (85%) | 32% |

**Table S7.** Recovery of a simulated shift of −12 h by reference design, with a pooled reference and pairs after 0 h. 300 simulated experiments per cell.

| Reference timepoints | Pairs at | Estimate (h), share recovered | | Interval excludes zero | | Samples on a timepoint | |
|---|---|---|---|---|---|---|---|
| | | 3 donors | 6 donors | 3 donors | 6 donors | 3 donors | 6 donors |
| 0, 72, 240 h | 72, 240 h | −8.3 (69%) | −8.7 (72%) | 67% | 100% | 48% | 42% |
| 0, 72, 168 h | 72, 168 h | −9.2 (76%) | −9.2 (77%) | 76% | 100% | 38% | 36% |
| 24, 72, 168 h | 24, 72, 168 h | −13.8 (115%) | −13.6 (114%) | 98% | 100% | 32% | 33% |
| 0, 24, 72 h | 24, 72 h | −13.6 (113%) | −13.1 (109%) | 99% | 100% | 32% | 33% |
| 0, 24, 72, 168 h | 24, 72, 168 h | −14.8 (124%) | −14.6 (121%) | 100% | 100% | 29% | 29% |
| 0, 24, 72, 168, 240 h | 24, 72, 168, 240 h | −13.7 (114%) | −13.2 (110%) | 96% | 100% | 25% | 25% |

**Table S8.** The paired difference in position at every timepoint. Control and Perturbed are mean positions; SD is the standard deviation of the difference between units; Same sign is the number of units whose difference has the sign of the mean; At an end is the share of the samples of both arms placed at the first or last point of the path.

| Comparison | Timepoint | Control | Perturbed | Difference | SD | Same sign | At an end |
|---|---|---|---|---|---|---|---|
| RHOG knockout, CD8 | 0 h | 0.44 | 0.36 | −0.08 | 0.07 | 2/3 | 0.50 |
| | 24 h | 24.64 | 23.96 | −0.68 | 0.80 | 2/3 | 0.00 |
| | 72 h | 82.00 | 68.24 | −13.76 | 10.65 | 3/3 | 0.00 |
| | 168 h | 172.44 | 161.60 | −10.84 | 5.65 | 3/3 | 0.00 |
| | 240 h | 238.20 | 237.00 | −1.20 | 1.78 | 2/3 | 0.33 |
| RHOG knockout, CD4 | 0 h | 0.64 | 0.40 | −0.24 | 0.21 | 2/3 | 0.50 |
| | 24 h | 25.12 | 24.40 | −0.72 | 1.68 | 1/3 | 0.00 |
| | 72 h | 79.76 | 71.28 | −8.48 | 1.69 | 3/3 | 0.00 |
| | 168 h | 172.84 | 159.68 | −13.16 | 9.62 | 3/3 | 0.00 |
| | 240 h | 237.84 | 236.76 | −1.08 | 1.87 | 1/3 | 0.33 |
| NR4A1 knockout | 0 h | 0.00 | 0.27 | +0.27 | 0.24 | 2/3 | 0.67 |
| | 6 h | 5.65 | 7.28 | +1.64 | 0.26 | 3/3 | 0.00 |
| | 24 h | 27.00 | 23.80 | −3.20 | 0.94 | 3/3 | 0.00 |
| | 72 h | 72.00 | 64.20 | −7.80 | 2.29 | 3/3 | 0.50 |
| SOCS3 knockout | 0 h | 0.00 | 0.00 | +0.00 | 0.00 | 3/3 | 1.00 |
| | 6 h | 5.92 | 7.64 | +1.73 | 0.70 | 3/3 | 0.00 |
| | 24 h | 30.24 | 23.30 | −6.94 | 1.03 | 3/3 | 0.00 |
| | 72 h | 72.00 | 62.22 | −9.78 | 0.92 | 3/3 | 0.50 |
| NR4A1 + SOCS3 knockout | 0 h | 0.00 | 0.00 | +0.00 | 0.00 | 3/3 | 1.00 |
| | 6 h | 5.79 | 7.58 | +1.78 | 0.57 | 3/3 | 0.00 |
| | 24 h | 29.52 | 23.35 | −6.17 | 0.42 | 3/3 | 0.00 |
| | 72 h | 72.00 | 61.32 | −10.68 | 0.81 | 3/3 | 0.50 |
| GSK-J4 | 104 h | 105.82 | 102.90 | −2.91 | 2.15 | 3/3 | 0.00 |
| | 120 h | 121.35 | 118.89 | −2.46 | 1.28 | 3/3 | 0.00 |
| | 144 h | 143.43 | 142.35 | −1.08 | 1.64 | 2/3 | 0.50 |
| Rab35 vs scrambled siRNA | 1 d | 1.02 | 1.03 | +0.01 | 0.03 | 1/3 | 0.33 |
| | 2 d | 2.04 | 2.04 | −0.01 | 0.11 | 2/3 | 0.00 |
| | 3 d | 2.89 | 3.13 | +0.24 | 0.06 | 3/3 | 0.00 |
| | 4 d | 3.86 | 4.05 | +0.19 | 0.11 | 3/3 | 0.00 |
| | 5 d | 4.92 | 4.88 | −0.04 | 0.07 | 1/3 | 0.33 |
| Scrambled siRNA vs lipid only | 1 d | 1.03 | 1.03 | −0.00 | 0.03 | 1/3 | 0.50 |
| | 2 d | 2.12 | 1.99 | −0.13 | 0.04 | 3/3 | 0.00 |
| | 3 d | 3.19 | 2.85 | −0.34 | 0.05 | 3/3 | 0.00 |
| | 4 d | 4.04 | 3.87 | −0.17 | 0.08 | 3/3 | 0.00 |
| | 5 d | 4.86 | 4.94 | +0.07 | 0.20 | 1/3 | 0.33 |
| Rab35 siRNA vs lipid only | 1 d | 1.01 | 1.02 | +0.01 | 0.01 | 2/3 | 0.33 |
| | 2 d | 2.11 | 1.97 | −0.13 | 0.10 | 3/3 | 0.00 |
| | 3 d | 3.04 | 3.01 | −0.03 | 0.05 | 2/3 | 0.00 |
| | 4 d | 3.99 | 4.01 | +0.03 | 0.10 | 1/3 | 0.00 |
| | 5 d | 4.89 | 4.90 | +0.01 | 0.14 | 1/3 | 0.50 |
| DMOG | 2 h | 2.58 | 2.15 | −0.43 | 0.37 | 7/7 | 0.00 |
| | 10 h | 13.39 | 8.86 | −4.54 | 0.55 | 7/7 | 0.00 |
| | 24 h | 24.00 | 20.49 | −3.51 | 1.88 | 7/7 | 0.50 |
| Oleic acid | 0.5 h | 0.70 | 0.72 | +0.01 | 0.02 | 3/9 | 0.56 |
| | 3 h | 3.28 | 4.96 | +1.68 | 1.84 | 8/9 | 0.00 |
| | 24 h | 25.55 | 25.59 | +0.04 | 2.23 | 5/9 | 0.00 |
| | 48 h | 46.40 | 49.12 | +2.72 | 5.45 | 5/9 | 0.00 |
| | 72 h | 65.36 | 65.05 | −0.31 | 1.16 | 3/9 | 0.44 |
| NICD3 | 0 d | 0.19 | 0.20 | +0.01 | 0.25 | 2/6 | 0.25 |
| | 3 d | 3.20 | 3.08 | −0.12 | 0.31 | 4/6 | 0.00 |
| | 5 d | 4.90 | 5.78 | +0.88 | 0.62 | 6/6 | 0.00 |
| | 7 d | 6.41 | 6.48 | +0.07 | 0.67 | 4/6 | 0.17 |

**Table S9.** Binomial thinning of the CD8 libraries of GSE266618. Each row is the mean over the draws at one depth.

| Pairs | Median reads (millions) | Draws | Mean shift [mean interval] (h) | Intervals excluding zero |
|---|---|---|---|---|
| Every paired timepoint | 30.70 | 1 | −5.31 [−9.89, −0.74] | 1/1 |
| | 3.07 | 5 | −5.41 [−9.76, −1.07] | 5/5 |
| | 0.92 | 5 | −5.59 [−9.74, −1.45] | 5/5 |
| | 0.31 | 5 | −6.16 [−12.68, +0.37] | 2/5 |
| | 0.09 | 5 | −4.67 [−11.25, +1.91] | 0/5 |
| | 0.03 | 5 | −2.57 [−7.46, +2.32] | 0/5 |
| 72 and 168 h | 30.70 | 1 | −12.30 [−21.41, −3.19] | 1/1 |
| | 3.07 | 5 | −12.39 [−21.17, −3.62] | 5/5 |
| | 0.92 | 5 | −12.97 [−21.87, −4.08] | 5/5 |
| | 0.31 | 5 | −14.83 [−31.20, +1.54] | 2/5 |
| | 0.09 | 5 | −10.89 [−26.73, +4.95] | 0/5 |
| | 0.03 | 5 | −6.56 [−13.96, +0.84] | 1/5 |

**Table S10.** The distance and direction tests in simulated experiments with seven donors, against a pooled and a control-only reference. Distance difference is the mean paired difference in distance from the path, perturbed minus control; $A$ is the mean agreement in direction. Rejection is at 0.05. A departure of 1 is the distance the trajectory covers in 12 h on average. 300 simulated experiments per row. The direction test has no power on a control-only reference, for the reason given in Section S4.

| Simulated situation | Distance difference | | Distance test rejects | | Agreement $A$ | | Direction test rejects | |
| --- | --- | --- | --- | --- | --- | --- | --- | --- |
| | Pooled | Control | Pooled | Control | Pooled | Control | Pooled | Control |
| Identical arms | +0.0001 | +0.0000 | 0.043 | 0.073 | +0.000 | +0.000 | 0.050 | 0.093 |
| Donors differ in timing, no shift on average | +0.0022 | +0.0023 | 0.123 | 0.107 | +0.001 | −0.001 | 0.057 | 0.073 |
| Delay of 12 h | +0.0313 | +0.0435 | 1.000 | 1.000 | +0.000 | −0.006 | 0.057 | 0.017 |
| Delay of 12 h along an unsampled bend | +0.0081 | +0.0251 | 0.393 | 0.993 | +0.041 | −0.043 | 0.993 | 0.000 |
| Departure of 0.1 | +0.0020 | +0.0029 | 0.113 | 0.193 | +0.016 | −0.014 | 0.657 | 0.000 |
| Departure of 0.2 | +0.0020 | +0.0054 | 0.113 | 0.490 | +0.059 | −0.044 | 1.000 | 0.000 |
| Delay of 12 h and departure of 0.2 | +0.0314 | +0.0475 | 1.000 | 1.000 | +0.056 | −0.046 | 1.000 | 0.000 |

**Table S11.** The distance and direction tests in the twelve comparisons, against a pooled and a control-only reference, with the donor or replicate as the unit. On the pooled reference the $P$ values are exact, and the smallest attainable is 0.25 with three units, 0.031 with six, 0.016 with seven and 0.0039 with nine. On the control-only reference the sign-flip calculation holds the control-derived path fixed, so those columns are sensitivity estimates and their $P$ values are not exact. Each donor’s direction is written on all genes of the comparison before donors are compared (Section S4). Share is the share of the squared length of the mean arm difference inside the span of the pooled path and Fold its ratio to the share expected of an unrelated direction.

| Comparison | Units | Distance difference, pooled | | Distance difference, control-only | | $A$, pooled | | $A$, control-only | | Along the path | |
| --- | --- | --- | --- | --- | --- | --- | --- | --- | --- | --- | --- |
| | | Mean [95% interval] | $P$ | Mean [95% interval] | $P$ | $A$ | $P$ | $A$ | $P$ | Share | Fold |
| RHOG knockout, CD8 | 3 | −0.006 [−0.142, +0.131] | 1.00 | +0.026 [−0.100, +0.151] | 0.50 | +0.317 | 0.25 | −0.231 | 1.00 | 0.299 | 149.3 |
| RHOG knockout, CD4 | 3 | +0.016 [−0.096, +0.129] | 1.00 | +0.040 [−0.047, +0.126] | 0.25 | +0.302 | 0.25 | −0.257 | 1.00 | 0.228 | 114.1 |
| NR4A1 knockout | 3 | −0.012 [−0.072, +0.049] | 0.50 | +0.142 [+0.103, +0.182] | 0.25 | +0.320 | 0.25 | −0.101 | 1.00 | 0.128 | 85.4 |
| SOCS3 knockout | 3 | −0.023 [−0.041, −0.006] | 0.25 | +0.078 [+0.057, +0.100] | 0.25 | +0.250 | 0.25 | −0.078 | 1.00 | 0.163 | 108.9 |
| NR4A1 + SOCS3 knockout | 3 | −0.036 [−0.082, +0.011] | 0.25 | +0.117 [+0.077, +0.157] | 0.25 | +0.304 | 0.25 | −0.097 | 1.00 | 0.156 | 103.8 |
| GSK-J4 | 3 | +0.056 [−0.189, +0.301] | 0.50 | +0.185 [+0.023, +0.347] | 0.25 | +0.484 | 0.25 | −0.246 | 1.00 | 0.118 | 78.7 |
| Rab35 vs scrambled siRNA | 3 | −0.062 [−0.197, +0.072] | 0.25 | +0.251 [+0.182, +0.319] | 0.25 | +0.868 | 0.25 | −0.432 | 1.00 | 0.095 | 47.5 |
| Scrambled siRNA vs lipid only | 3 | +0.084 [−0.065, +0.232] | 0.25 | +0.321 [+0.190, +0.453] | 0.25 | +0.889 | 0.25 | −0.420 | 1.00 | 0.123 | 61.5 |
| Rab35 siRNA vs lipid only | 3 | +0.014 [−0.026, +0.054] | 0.50 | +0.250 [+0.188, +0.313] | 0.25 | +0.883 | 0.25 | −0.400 | 1.00 | 0.107 | 53.7 |
| DMOG | 7 | −0.024 [−0.058, +0.011] | 0.17 | +0.321 [+0.284, +0.359] | 0.016 | +0.834 | 0.016 | −0.100 | 1.00 | 0.120 | 79.7 |
| Oleic acid | 9 | +0.007 [−0.007, +0.021] | 0.25 | +0.058 [+0.046, +0.069] | 0.0039 | +0.485 | 0.0039 | −0.092 | 1.00 | 0.023 | 11.5 |
| NICD3 | 6 | −0.059 [−0.095, −0.024] | 0.031 | +0.073 [+0.018, +0.129] | 0.062 | +0.352 | 0.031 | −0.103 | 1.00 | 0.021 | 14.3 |

**Table S12.** cellAlign and Genes2Genes. (**a**) cellAlign offsets, perturbed arm against control arm, beside the tclock estimate. (**b**) cellAlign offsets with each control donor or replicate as the query and the other controls as the reference. (**c**) Genes2Genes alignment of the perturbed arm to its control arm in four comparisons.

**a**

| Comparison | cellAlign offset, mean (h) | Median (h) | Matched points behind | tclock shift [95% interval] (h) |
| --- | --- | --- | --- | --- |
| RHOG knockout, CD8 | −19.3 | −13.3 | 96% | −5.3 [−9.9, −0.7] |
| RHOG knockout, CD4 | −18.9 | −13.3 | 90% | −4.7 [−8.3, −1.2] |
| NR4A1 knockout | −10.1 | −9.4 | 81% | −2.3 [−3.7, −0.8] |
| SOCS3 knockout | −10.1 | −9.2 | 82% | −3.7 [−5.0, −2.5] |
| NR4A1 + SOCS3 knockout | −10.7 | −9.8 | 88% | −3.8 [−3.9, −3.6] |
| DMOG | −3.7 | −3.1 | 97% | −2.8 [−3.6, −2.1] |

**b**

| Study | Query | Offset, mean (h) | Median (h) | Matched points behind |
| --- | --- | --- | --- | --- |
| GSE266618, CD8 | Control donor D1 | +1.8 | +2.4 | 34% |
| | Control donor D2 | +13.7 | +4.8 | 14% |
| | Control donor D3 | −19.1 | −13.3 | 91% |
| GSE272885 | Control replicate 1 | +2.8 | +0.4 | 35% |
| | Control replicate 2 | −2.4 | +0.0 | 45% |
| | Control replicate 3 | −2.6 | −0.4 | 51% |
| GSE165998 | Untreated donor B | +3.3 | +2.8 | 0% |
| | Untreated donor C | −1.0 | +0.0 | 48% |
| | Untreated donor D | −1.0 | +0.0 | 45% |
| | Untreated donor E | −3.3 | −3.0 | 81% |
| | Untreated donor F | +3.2 | +3.0 | 10% |
| | Untreated donor G | −1.0 | +0.0 | 48% |
| | Untreated donor H | −3.6 | −3.0 | 95% |

**c**

| Comparison | Matched bins | Insertions | Deletions | Offset (h) | Genes matched at every bin |
| --- | --- | --- | --- | --- | --- |
| RHOG knockout, CD8 | 15 | 0 | 0 | 0.0 | 100% |
| NR4A1 knockout | 15 | 0 | 0 | 0.0 | 100% |
| SOCS3 knockout | 15 | 0 | 0 | 0.0 | 100% |
| NR4A1 + SOCS3 knockout | 15 | 0 | 0 | 0.0 | 100% |

**Table S13.** The pooled screen: the eight knockouts furthest behind and the four furthest ahead by calibrated position score. Raw shift is the position of the knockout minus that of the control pool of its lane, averaged over lanes. $Z$ is scored against control groups of one half of each lane's non-targeting cells and its null drawn from the other half; false discovery rates (FDR) are given as description (Section S6). The last column is membership of the twelve knockouts that the original study recognised from their transcriptomes at 24 h.

| Knockout | Lanes | Mean cells | Raw shift (h) | Position $Z$ | FDR | Residual $Z$ | FDR | Recognised at 24 h |
|---|---|---|---|---|---|---|---|---|
| *Irf9* | 9 | 57 | $-17.8$ | $-3.38$ | 0.064 | $-15.4$ | 0.0031 | yes |
| *Ifnar1* | 9 | 51 | $-17.9$ | $-3.36$ | 0.017 | $-19.1$ | 0.0031 | yes |
| *Stat2* | 9 | 28 | $-17.7$ | $-3.12$ | 0.064 | $-10.3$ | 0.0031 | yes |
| *Jak1* | 9 | 30 | $-17.6$ | $-3.08$ | 0.050 | $-21.2$ | 0.0031 | yes |
| *Tyk2* | 8 | 42 | $-17.9$ | $-3.00$ | 0.082 | $-3.8$ | 0.0056 | yes |
| *Ube2d3* | 9 | 25 | $-16.8$ | $-2.85$ | 0.064 | $-0.4$ | 0.97 | no |
| *Med8* | 9 | 34 | $-16.7$ | $-2.85$ | 0.064 | $-3.9$ | 0.0077 | no |
| *Brd1* | 9 | 29 | $-16.4$ | $-2.65$ | 0.24 | $-1.8$ | 0.40 | no |
| *Ep400* | 8 | 27 | $+0.6$ | $+3.02$ | 0.064 | $-0.8$ | 0.89 | yes |
| *Phip* | 9 | 27 | $+0.4$ | $+3.27$ | 0.064 | $-0.5$ | 0.97 | no |
| *Prmt1* | 9 | 34 | $+1.8$ | $+3.57$ | 0.017 | $-0.6$ | 0.97 | no |
| *Myc* | 9 | 29 | $+2.2$ | $+3.62$ | 0.050 | $+0.0$ | 0.99 | no |

**Table S14.** Calibrated scores against the per-knockout results of the original study. Scores are absolute values. In and Out are knockouts inside and outside each published set.

| Score | Comparison | $n$ in | $n$ out | Median in | Median out | Statistic | $P$ |
|---|---|---|---|---|---|---|---|
| Position | Recognised at 6 h, against the rest | 25 | 109 | 1.44 | 0.77 | Mann–Whitney, one-sided | 0.0074 |
| Position | Recognised at 24 h, against the rest | 12 | 122 | 2.73 | 0.78 | Mann–Whitney, one-sided | $5.9 \times 10^{-4}$ |
| Position | Differential expression reported, against the rest | 28 | 106 | 1.42 | 0.78 | Mann–Whitney, one-sided | 0.0091 |
| Position | Genes differentially expressed, within the knockouts that have any reported | 28 | – | – | – | Spearman $\rho$ 0.29 | 0.14 |
| Position | Genes differentially expressed, all knockouts, none reported counted as zero | 134 | – | – | – | Spearman $\rho$ 0.22 | 0.012 |
| Residual | Recognised at 6 h, against the rest | 25 | 109 | 2.70 | 0.85 | Mann–Whitney, one-sided | $8.4 \times 10^{-4}$ |
| Residual | Recognised at 24 h, against the rest | 12 | 122 | 7.76 | 0.86 | Mann–Whitney, one-sided | $4.4 \times 10^{-4}$ |
| Residual | Differential expression reported, against the rest | 28 | 106 | 2.22 | 0.81 | Mann–Whitney, one-sided | $7.9 \times 10^{-4}$ |
| Residual | Genes differentially expressed, within the knockouts that have any reported | 28 | – | – | – | Spearman $\rho$ 0.47 | 0.012 |
| Residual | Genes differentially expressed, all knockouts, none reported counted as zero | 134 | – | – | – | Spearman $\rho$ 0.29 | $6.1 \times 10^{-4}$ |

**Table S15.** Linear mixed models beside the analysis of donor means, in the simulated experiments of Supplementary Table S4. Donor: Student $t$ on donor means. Int.: a mixed model with a random intercept for the donor. Slope: a mixed model in which the effect of the perturbation also varies between donors, with Satterthwaite degrees of freedom, and KR the same model with those of Kenward and Roger. Coverage is of the mean of the estimator. Interval excludes zero is the share of experiments with $P \leq 0.05$ for the perturbation: the false positive rate in the rows without a shift and the power in the rows with one. Singular is the share of experiments in which the fit of the second model was singular. 400 simulated experiments per row.

| Shift, donors | $\tau$ (h) | ICC | Coverage of the 95% interval | | | | Mean width (h) | | | | Interval excludes zero | | | | Singular |
|---|---|---|---|---|---|---|---|---|---|---|---|---|---|---|---|
| | | | Donor | Int. | Slope | Slope, KR | Donor | Int. | Slope | Slope, KR | Donor | Int. | Slope | Slope, KR | slope fits |
| −12 h, 3 donors | 0 | −0.01 | 0.958 | 0.948 | 0.960 | 0.998 | 11.6 | 6.7 | 10.5 | 14.9 | 0.983 | 1.000 | 0.983 | 0.983 | 80% |
| | 1 | 0.06 | 0.963 | 0.932 | 0.973 | 1.000 | 13.3 | 6.8 | 12.4 | 16.0 | 0.960 | 1.000 | 0.960 | 0.958 | 65% |
| | 2 | 0.16 | 0.958 | 0.900 | 0.963 | 0.995 | 16.3 | 7.1 | 15.6 | 18.4 | 0.892 | 1.000 | 0.892 | 0.892 | 48% |
| | 3 | 0.27 | 0.960 | 0.850 | 0.948 | 0.993 | 20.2 | 7.6 | 19.6 | 21.8 | 0.755 | 1.000 | 0.755 | 0.752 | 34% |
| | 4 | 0.36 | 0.950 | 0.790 | 0.948 | 0.990 | 24.6 | 8.2 | 24.1 | 25.7 | 0.585 | 0.998 | 0.588 | 0.575 | 23% |
| | 6 | 0.51 | 0.960 | 0.718 | 0.945 | 0.975 | 33.3 | 9.5 | 32.8 | 33.9 | 0.362 | 0.983 | 0.370 | 0.362 | 15% |
| | 10 | 0.66 | 0.925 | 0.615 | 0.932 | 0.948 | 48.1 | 12.2 | 48.0 | 48.5 | 0.190 | 0.848 | 0.193 | 0.182 | 6% |
| −12 h, 6 donors | 0 | 0.00 | 0.965 | 0.943 | 0.978 | 0.993 | 5.1 | 4.1 | 5.2 | 5.8 | 1.000 | 1.000 | 1.000 | 1.000 | 78% |
| | 1 | 0.05 | 0.978 | 0.945 | 0.978 | 0.998 | 5.7 | 4.2 | 5.7 | 6.2 | 1.000 | 1.000 | 1.000 | 1.000 | 58% |
| | 2 | 0.17 | 0.960 | 0.900 | 0.963 | 0.978 | 7.0 | 4.4 | 7.0 | 7.3 | 1.000 | 1.000 | 1.000 | 1.000 | 30% |
| | 3 | 0.30 | 0.963 | 0.833 | 0.960 | 0.965 | 8.7 | 4.8 | 8.7 | 8.8 | 1.000 | 1.000 | 1.000 | 1.000 | 15% |
| | 4 | 0.41 | 0.943 | 0.770 | 0.948 | 0.950 | 10.6 | 5.1 | 10.6 | 10.7 | 0.998 | 1.000 | 0.998 | 0.998 | 6% |
| | 6 | 0.58 | 0.938 | 0.665 | 0.935 | 0.938 | 14.5 | 6.0 | 14.5 | 14.5 | 0.955 | 1.000 | 0.953 | 0.955 | 1% |
| | 10 | 0.73 | 0.935 | 0.595 | 0.935 | 0.935 | 21.4 | 7.9 | 21.4 | 21.4 | 0.685 | 0.988 | 0.685 | 0.685 | 0% |
| 0 h, 3 donors | 0 | −0.01 | 0.938 | 0.940 | 0.960 | 1.000 | 10.7 | 6.2 | 9.7 | 13.8 | 0.060 | 0.062 | 0.043 | 0.000 | 79% |
| | 1 | 0.04 | 0.945 | 0.930 | 0.958 | 1.000 | 11.5 | 6.3 | 10.7 | 14.5 | 0.055 | 0.070 | 0.043 | 0.000 | 73% |
| | 2 | 0.12 | 0.953 | 0.915 | 0.963 | 1.000 | 13.6 | 6.6 | 15.6 | 16.0 | 0.045 | 0.087 | 0.040 | 0.000 | 60% |
| | 3 | 0.20 | 0.953 | 0.875 | 0.953 | 0.995 | 16.3 | 7.1 | 15.4 | 18.1 | 0.045 | 0.128 | 0.043 | 0.005 | 47% |
| | 4 | 0.28 | 0.958 | 0.845 | 0.943 | 0.995 | 19.4 | 7.6 | 18.5 | 20.7 | 0.043 | 0.152 | 0.050 | 0.005 | 38% |
| | 6 | 0.41 | 0.968 | 0.767 | 0.943 | 0.988 | 26.0 | 8.9 | 25.5 | 26.9 | 0.040 | 0.217 | 0.060 | 0.013 | 23% |
| | 10 | 0.58 | 0.958 | 0.695 | 0.940 | 0.975 | 40.5 | 11.9 | 40.3 | 41.0 | 0.045 | 0.315 | 0.068 | 0.030 | 10% |
| 0 h, 6 donors | 0 | 0.00 | 0.958 | 0.925 | 0.968 | 0.988 | 4.6 | 3.7 | 4.7 | 5.2 | 0.048 | 0.072 | 0.033 | 0.013 | 78% |
| | 1 | 0.03 | 0.958 | 0.943 | 0.970 | 0.988 | 5.0 | 3.8 | 5.0 | 5.5 | 0.043 | 0.062 | 0.035 | 0.013 | 66% |
| | 2 | 0.11 | 0.958 | 0.905 | 0.968 | 0.975 | 5.8 | 4.0 | 5.8 | 6.2 | 0.043 | 0.095 | 0.035 | 0.028 | 46% |
| | 3 | 0.21 | 0.953 | 0.873 | 0.958 | 0.965 | 7.0 | 4.3 | 7.0 | 7.2 | 0.050 | 0.140 | 0.040 | 0.030 | 23% |
| | 4 | 0.30 | 0.945 | 0.823 | 0.945 | 0.958 | 8.3 | 4.7 | 8.3 | 8.4 | 0.058 | 0.190 | 0.052 | 0.045 | 14% |
| | 6 | 0.46 | 0.940 | 0.730 | 0.945 | 0.948 | 11.4 | 5.5 | 11.3 | 11.4 | 0.068 | 0.282 | 0.065 | 0.062 | 4% |
| | 10 | 0.65 | 0.948 | 0.637 | 0.945 | 0.948 | 18.0 | 7.5 | 18.0 | 18.0 | 0.062 | 0.370 | 0.060 | 0.060 | 0% |

**Table S16.** Simulated experiments built from the untreated monocytes of GSE165998 (seven donors; 0, 2, 10 and 24 h). (**a**) Coverage and false positives against the spread $\tau$ of the donors’ own shifts, as in Supplementary Table S4: Student $t$ intervals and the exact sign-flip test with the donor and with the pair as the unit; 400 experiments per row. With three donors the sign-flip test on donors cannot return less than 0.25. (**b**) Recovery of a simulated shift with seven donors and $\tau = 0.5$ h, as mean estimate in hours over the pairs after 0 h and at each timepoint, for a path built from both arms and for one built from the control arm alone; 300 experiments per row.

**a**

| Shift, donors | $\tau$ (h) | ICC | Target (h) | Coverage | | Mean width (h) | | Interval excludes zero | | Sign-flip $P \leq 0.05$ | |
|---|---|---|---|---|---|---|---|---|---|---|---|
| | | | | Donor | Pair | Donor | Pair | Donor | Pair | Donor | Pair |
| −2 h, 3 donors | 0 | 0.00 | −2.86 | 0.965 | 1.000 | 1.52 | 1.86 | 1.000 | 1.000 | 0.000 | 1.000 |
| | 0.25 | 0.14 | −2.80 | 0.953 | 0.995 | 2.17 | 1.86 | 0.988 | 1.000 | 0.000 | 1.000 |
| | 0.5 | 0.32 | −2.72 | 0.948 | 0.978 | 3.13 | 1.92 | 0.868 | 1.000 | 0.000 | 1.000 |
| | 0.75 | 0.44 | −2.64 | 0.935 | 0.912 | 4.17 | 2.02 | 0.665 | 1.000 | 0.000 | 1.000 |
| | 1 | 0.53 | −2.56 | 0.927 | 0.848 | 5.14 | 2.15 | 0.515 | 0.980 | 0.000 | 0.970 |
| | 1.5 | 0.62 | −2.44 | 0.915 | 0.750 | 6.83 | 2.44 | 0.302 | 0.905 | 0.000 | 0.890 |
| | 2 | 0.66 | −2.35 | 0.920 | 0.720 | 8.29 | 2.77 | 0.217 | 0.795 | 0.000 | 0.765 |
| −2 h, 6 donors | 0 | 0.02 | −2.81 | 0.978 | 1.000 | 0.66 | 1.34 | 1.000 | 1.000 | 1.000 | 1.000 |
| | 0.25 | 0.24 | −2.76 | 0.965 | 1.000 | 0.95 | 1.32 | 1.000 | 1.000 | 1.000 | 1.000 |
| | 0.5 | 0.50 | −2.69 | 0.970 | 1.000 | 1.42 | 1.33 | 1.000 | 1.000 | 1.000 | 1.000 |
| | 0.75 | 0.63 | −2.61 | 0.958 | 0.935 | 1.91 | 1.39 | 1.000 | 1.000 | 0.983 | 1.000 |
| | 1 | 0.70 | −2.54 | 0.958 | 0.873 | 2.37 | 1.48 | 0.990 | 1.000 | 0.845 | 1.000 |
| | 1.5 | 0.76 | −2.44 | 0.953 | 0.795 | 3.14 | 1.69 | 0.845 | 0.995 | 0.562 | 0.995 |
| | 2 | 0.78 | −2.37 | 0.953 | 0.765 | 3.82 | 1.93 | 0.655 | 0.963 | 0.345 | 0.963 |
| 0 h, 3 donors | 0 | 0.01 | −0.00 | 0.953 | 0.955 | 1.28 | 0.73 | 0.048 | 0.045 | 0.000 | 0.055 |
| | 0.25 | 0.13 | −0.06 | 0.965 | 0.953 | 1.77 | 0.85 | 0.033 | 0.070 | 0.000 | 0.077 |
| | 0.5 | 0.30 | −0.14 | 0.960 | 0.845 | 2.63 | 1.07 | 0.030 | 0.140 | 0.000 | 0.128 |
| | 0.75 | 0.40 | −0.21 | 0.945 | 0.792 | 3.49 | 1.30 | 0.037 | 0.195 | 0.000 | 0.180 |
| | 1 | 0.49 | −0.28 | 0.935 | 0.762 | 4.38 | 1.54 | 0.050 | 0.235 | 0.000 | 0.225 |
| | 1.5 | 0.59 | −0.39 | 0.917 | 0.708 | 5.99 | 2.00 | 0.052 | 0.300 | 0.000 | 0.273 |
| | 2 | 0.63 | −0.46 | 0.922 | 0.703 | 7.56 | 2.47 | 0.052 | 0.323 | 0.000 | 0.307 |
| 0 h, 6 donors | 0 | 0.00 | +0.01 | 0.932 | 0.938 | 0.57 | 0.49 | 0.065 | 0.058 | 0.033 | 0.060 |
| | 0.25 | 0.16 | −0.05 | 0.965 | 0.922 | 0.79 | 0.57 | 0.037 | 0.085 | 0.028 | 0.085 |
| | 0.5 | 0.36 | −0.12 | 0.958 | 0.833 | 1.15 | 0.70 | 0.055 | 0.147 | 0.025 | 0.145 |
| | 0.75 | 0.49 | −0.19 | 0.932 | 0.775 | 1.55 | 0.87 | 0.058 | 0.228 | 0.020 | 0.223 |
| | 1 | 0.57 | −0.26 | 0.922 | 0.748 | 1.94 | 1.05 | 0.055 | 0.285 | 0.020 | 0.282 |
| | 1.5 | 0.66 | −0.37 | 0.922 | 0.715 | 2.71 | 1.41 | 0.058 | 0.340 | 0.020 | 0.338 |
| | 2 | 0.70 | −0.44 | 0.932 | 0.698 | 3.42 | 1.74 | 0.065 | 0.343 | 0.025 | 0.343 |

**b**

| Reference | Simulated shift (h) | Mean after 0 h (recovered) | At 2 h | At 10 h | At 24 h | On a timepoint |
|---|---|---|---|---|---|---|
| Both arms pooled | −1 | −1.40 (140%) | −2.19 | −1.34 | −0.69 | 15% |
| | −2 | −2.67 (134%) | −4.00 | −2.63 | −1.39 | 13% |
| | −4 | −4.25 (106%) | −4.79 | −5.25 | −2.70 | 13% |
| Control arm only | −1 | −1.01 (101%) | −1.01 | −1.33 | −0.70 | 8% |
| | −2 | −1.93 (96%) | −1.76 | −2.46 | −1.57 | 6% |
| | −4 | −3.31 (83%) | −1.94 | −4.57 | −3.40 | 8% |

**Table S17.** RAPToR, given its recommended input, on the twelve comparisons. (**a**) RAPToR's ages in place of the positions of tclock, as shift [95% interval] with the donor or replicate as the unit, in hours (h) or days (d). Both tools were given the same samples and the same held-out reference samples. $P$ values are from the sign-flip test on the pooled reference. Rank corr. is the Spearman correlation between RAPToR's age and the position from tclock over all samples of the comparison, on the pooled reference. (**b**) The shift on the pooled reference when one of the four choices in which the procedures differ is changed from RAPToR's to that of tclock: a polyline through timepoint means in place of the spline, the matrix of tclock in place of RAPToR's input, Pearson in place of Spearman correlation, and the 2000 most variable genes in place of all.

**a**

| | | Reference from both arms pooled | | | | Reference from the control arm | | |
|---|---|---|---|---|---|---|---|---|
| Comparison | Unit | RAPToR ages | $P$ | tclock positions | $P$ | RAPToR ages | tclock positions | Rank corr. |
| RHOG knockout, CD8 | h | −3.96 [−6.25, −1.67] | 0.25 | −5.31 [−9.89, −0.74] | 0.25 | −3.82 [−7.63, −0.01] | −5.42 [−7.12, −3.71] | 0.98 |
| RHOG knockout, CD4 | h | −2.48 [−5.64, +0.68] | 0.25 | −4.74 [−8.30, −1.18] | 0.25 | −2.12 [−5.00, +0.76] | −4.17 [−6.15, −2.19] | 0.98 |
| NR4A1 knockout | h | −0.10 [−0.39, +0.18] | 0.50 | −2.27 [−3.74, −0.81] | 0.25 | −0.11 [−0.28, +0.06] | −2.02 [−4.19, +0.16] | 0.97 |
| SOCS3 knockout | h | −0.17 [−0.38, +0.04] | 0.25 | −3.75 [−5.04, −2.45] | 0.25 | −0.28 [−0.52, −0.05] | −3.60 [−4.19, −3.00] | 0.97 |
| NR4A1 + SOCS3 knockout | h | −0.28 [−0.46, −0.11] | 0.25 | −3.77 [−3.92, −3.61] | 0.25 | −0.36 [−0.56, −0.16] | −3.97 [−4.64, −3.30] | 0.98 |
| GSK-J4 | h | −1.90 [−3.11, −0.69] | 0.25 | −2.15 [−4.10, −0.21] | 0.25 | −2.25 [−4.97, +0.46] | −2.97 [−5.01, −0.92] | 0.98 |
| Rab35 vs scrambled siRNA | d | +0.11 [+0.07, +0.15] | 0.25 | +0.08 [−0.01, +0.17] | 0.25 | +0.13 [−0.08, +0.33] | +0.08 [−0.11, +0.27] | 1.00 |
| Scrambled siRNA vs lipid only | d | −0.17 [−0.23, −0.12] | 0.25 | −0.11 [−0.20, −0.02] | 0.25 | −0.14 [−0.25, −0.03] | −0.07 [−0.14, +0.01] | 0.99 |
| Rab35 siRNA vs lipid only | d | +0.02 [−0.06, +0.09] | 0.50 | −0.02 [−0.20, +0.15] | 0.50 | −0.07 [−0.17, +0.04] | −0.02 [−0.24, +0.20] | 0.99 |
| DMOG | h | −1.32 [−2.81, +0.16] | 0.016 | −2.83 [−3.57, −2.08] | 0.016 | −2.57 [−4.68, −0.47] | −1.59 [−2.40, −0.77] | 0.99 |
| Oleic acid | h | +1.31 [−0.15, +2.78] | 0.051 | +0.83 [−0.33, +1.99] | 0.15 | +1.36 [−0.21, +2.92] | +0.79 [−0.42, +2.00] | 0.97 |
| NICD3 | d | +0.16 [+0.01, +0.31] | 0.062 | +0.21 [−0.05, +0.47] | 0.12 | +0.12 [−0.05, +0.29] | +0.26 [+0.02, +0.50] | 0.95 |

**b**

| | | | One choice changed to that of tclock | | | | |
|---|---|---|---|---|---|---|---|
| Comparison | Unit | RAPToR as recommended | Polyline | Input | Pearson | 2000 genes | tclock |
| RHOG knockout, CD8 | h | −3.96 | −4.93 | −3.46 | −4.08 | −3.90 | −5.31 |
| RHOG knockout, CD4 | h | −2.48 | −3.88 | −2.58 | −2.48 | −2.80 | −4.74 |
| NR4A1 knockout | h | −0.10 | −1.13 | −0.23 | +0.01 | −0.32 | −2.27 |
| SOCS3 knockout | h | −0.17 | −4.78 | −0.68 | −0.07 | −0.32 | −3.75 |
| NR4A1 + SOCS3 knockout | h | −0.28 | −5.13 | −0.90 | −0.17 | −0.57 | −3.77 |
| GSK-J4 | h | −1.90 | −1.35 | −1.89 | −1.96 | −1.89 | −2.15 |
| Rab35 vs scrambled siRNA | d | +0.11 | +0.06 | +0.06 | +0.12 | +0.15 | +0.08 |
| Scrambled siRNA vs lipid only | d | −0.17 | −0.16 | −0.17 | −0.18 | −0.20 | −0.11 |
| Rab35 siRNA vs lipid only | d | +0.02 | −0.06 | +0.02 | +0.01 | +0.04 | −0.02 |
| DMOG | h | −1.32 | −2.36 | −1.38 | −1.30 | −0.57 | −2.83 |
| Oleic acid | h | +1.31 | +1.48 | +0.14 | +1.78 | +0.88 | +0.83 |
| NICD3 | d | +0.16 | +0.13 | −0.01 | +0.17 | +0.31 | +0.21 |

**Table S18.** Control samples placed against their known sampling time. (**a**) By series. Error is the mean absolute difference between position and sampling time, in the unit of the series; Of gap is the same as a share of the gap between the two neighbouring timepoints; Between is the number of held-out samples placed between their neighbours and not on one of them; Nearest is the error of naming the nearer neighbouring timepoint instead. The timepoint is withheld from the path after preprocessing. (**b**) Mean and range of the placements at every timepoint.

**a**

| | | | Timepoint in the path | | Timepoint held out of the path | | | | | | | |
|---|---|---|---|---|---|---|---|---|---|---|---|---|
| | | | tclock | | | tclock | | | RAPToR | | | |
| Control series (unit) | Units | Samples | Error | Rank corr. | Samples | Between | Error | Of gap | Between | Error | Of gap | Nearest |
| GSE266618 CD8 (h) | 3 | 15 | 4.37 | 0.98 | 9 | 6 | 30.60 | 31% | 8 | 47.97 | 41% | 48.00 |
| GSE266618 CD4 (h) | 3 | 15 | 4.02 | 0.98 | 9 | 6 | 25.53 | 28% | 9 | 55.20 | 45% | 48.00 |
| GSE272885 (h) | 3 | 12 | 0.13 | 0.98 | 6 | 0 | 37.00 | 101% | 3 | 36.59 | 104% | 12.00 |
| GSE305767 (h) | 3 | 12 | 0.85 | 0.97 | 6 | 3 | 13.01 | 34% | 6 | 3.50 | 10% | 12.00 |
| GSE209876 Scr (d) | 3 | 15 | 0.11 | 0.98 | 9 | 9 | 0.35 | 18% | 9 | 0.34 | 17% | 1.00 |
| GSE209876 Mock (d) | 3 | 15 | 0.09 | 0.98 | 9 | 9 | 0.30 | 15% | 9 | 0.30 | 15% | 1.00 |
| GSE165998 (h) | 7 | 28 | 0.45 | 0.97 | 14 | 0 | 8.00 | 42% | 14 | 6.95 | 35% | 5.00 |
| GSE231458 (h) | 9 | 45 | 2.62 | 0.98 | 27 | 12 | 9.96 | 24% | 11 | 16.34 | 36% | 15.83 |
| GSE168126 (d) | 6 | 24 | 0.42 | 0.97 | 12 | 9 | 0.98 | 20% | 12 | 0.62 | 13% | 2.00 |
| All series | | 181 | | | 101 | 54 | | 31% | 81 | | 33% | |

**b**

| | | | Timepoint in the path | | Timepoint held out of the path | | | | |
|---|---|---|---|---|---|---|---|---|---|
| | | | tclock position | | | tclock position | | RAPToR age | |
| Control series (unit) | Sampled at | Samples | Mean | Range | Neighbours | Mean | Range | Mean | Range |
| GSE266618 CD8 (h) | 0 | 3 | 0.40 | 0.00 to 1.20 | – | – | – | – | – |
| | 24 | 3 | 24.72 | 24.00 to 25.44 | 0 and 72 | 71.82 | 71.82 to 71.82 | 63.30 | 61.20 to 65.10 |
| | 72 | 3 | 75.04 | 58.08 to 94.08 | 24 and 168 | 79.44 | 66.30 to 93.84 | 99.00 | 18.60 to 141.90 |
| | 168 | 3 | 167.88 | 157.92 to 174.12 | 72 and 240 | 200.73 | 178.26 to 212.91 | 210.00 | 205.50 to 215.10 |
| | 240 | 3 | 238.20 | 236.76 to 240.00 | – | – | – | – | – |
| GSE266618 CD4 (h) | 0 | 3 | 0.56 | 0.00 to 1.20 | – | – | – | – | – |
| | 24 | 3 | 24.88 | 23.04 to 27.60 | 0 and 72 | 71.82 | 71.82 to 71.82 | 61.20 | 59.70 to 62.10 |
| | 72 | 3 | 74.64 | 63.36 to 89.76 | 24 and 168 | 91.68 | 79.80 to 103.02 | 137.80 | 130.50 to 144.30 |
| | 168 | 3 | 165.44 | 161.28 to 173.76 | 72 and 240 | 173.43 | 162.51 to 181.41 | 132.80 | 92.40 to 209.10 |
| | 240 | 3 | 237.60 | 234.60 to 240.00 | – | – | – | – | – |
| GSE272885 (h) | 0 | 3 | 0.00 | 0.00 to 0.00 | – | – | – | – | – |
| | 6 | 3 | 6.11 | 5.80 to 6.50 | 0 and 24 | 40.00 | 24.00 to 72.00 | 42.27 | 18.99 to 54.27 |
| | 24 | 3 | 24.24 | 24.12 to 24.48 | 6 and 72 | 48.00 | 0.00 to 72.00 | 47.07 | 3.24 to 69.03 |
| | 72 | 3 | 71.94 | 71.82 to 72.00 | – | – | – | – | – |
| GSE305767 (h) | 96 | 3 | 96.72 | 96.00 to 98.10 | – | – | – | – | – |
| | 104 | 3 | 104.03 | 102.60 to 105.70 | 96 and 120 | 106.02 | 104.82 to 106.62 | 102.90 | 101.40 to 105.18 |
| | 120 | 3 | 120.20 | 119.74 to 121.05 | 104 and 144 | 144.00 | 144.00 to 144.00 | 125.12 | 121.92 to 130.08 |
| | 144 | 3 | 142.92 | 142.29 to 144.00 | – | – | – | – | – |
| GSE209876 Scr (d) | 1 | 3 | 1.03 | 1.00 to 1.08 | – | – | – | – | – |
| | 2 | 3 | 2.06 | 1.88 to 2.33 | 1 and 3 | 2.46 | 2.32 to 2.59 | 2.24 | 2.01 to 2.44 |
| | 3 | 3 | 3.02 | 2.94 to 3.13 | 2 and 4 | 3.28 | 3.21 to 3.36 | 3.31 | 3.25 to 3.35 |
| | 4 | 3 | 4.05 | 3.75 to 4.25 | 3 and 5 | 4.32 | 4.12 to 4.44 | 4.48 | 4.26 to 4.66 |
| | 5 | 3 | 4.91 | 4.84 to 5.00 | – | – | – | – | – |
| GSE209876 Mock (d) | 1 | 3 | 1.02 | 1.00 to 1.03 | – | – | – | – | – |
| | 2 | 3 | 2.04 | 1.94 to 2.23 | 1 and 3 | 2.30 | 2.20 to 2.48 | 2.06 | 1.95 to 2.21 |
| | 3 | 3 | 3.00 | 2.98 to 3.02 | 2 and 4 | 3.27 | 3.23 to 3.33 | 3.30 | 3.25 to 3.38 |
| | 4 | 3 | 4.02 | 3.79 to 4.14 | 3 and 5 | 4.33 | 4.10 to 4.50 | 4.50 | 4.35 to 4.62 |
| | 5 | 3 | 4.87 | 4.66 to 5.00 | – | – | – | – | – |
| GSE165998 (h) | 0 | 7 | 0.06 | 0.00 to 0.19 | – | – | – | – | – |
| | 2 | 7 | 2.34 | 1.73 to 3.45 | 0 and 10 | 0.00 | 0.00 to 0.00 | 3.05 | 1.83 to 4.05 |
| | 10 | 7 | 10.25 | 9.63 to 10.88 | 2 and 24 | 24.00 | 24.00 to 24.00 | 22.79 | 22.65 to 23.04 |
| | 24 | 7 | 23.27 | 22.11 to 24.00 | – | – | – | – | – |
| GSE231458 (h) | 0.5 | 9 | 0.71 | 0.50 to 1.27 | – | – | – | – | – |
| | 3 | 9 | 3.50 | 2.59 to 5.62 | 0.5 and 24 | 0.50 | 0.50 to 0.50 | 3.92 | 1.39 to 7.29 |
| | 24 | 9 | 26.85 | 22.43 to 31.68 | 3 and 48 | 47.66 | 44.74 to 50.58 | 47.70 | 46.44 to 48.23 |
| | 48 | 9 | 48.67 | 42.96 to 54.00 | 24 and 72 | 44.28 | 41.76 to 46.26 | 29.36 | 23.65 to 70.93 |
| | 72 | 9 | 66.60 | 58.80 to 72.00 | – | – | – | – | – |
| GSE168126 (d) | 0 | 6 | 0.14 | 0.00 to 0.28 | – | – | – | – | – |
| | 3 | 6 | 3.29 | 2.77 to 3.77 | 0 and 5 | 4.68 | 4.05 to 5.00 | 3.84 | 3.02 to 4.61 |
| | 5 | 6 | 5.24 | 4.53 to 5.84 | 3 and 7 | 5.26 | 4.97 to 5.57 | 5.33 | 4.89 to 6.08 |
| | 7 | 6 | 6.40 | 5.87 to 7.00 | – | – | – | – | – |

**Table S19.** The eight comparisons from the five series added by rule (Section S7), with the settings of the primary analysis and the donor as the unit. Shifts are in hours, and in days for the two SARS-CoV-2 comparisons, as shift [95% interval]; $P$ is the exact sign-flip $P$ value on the pooled reference and Floor its smallest attainable value. The control-only reference and RAPToR's ages are sensitivity estimates. $A$ is the agreement in direction on the pooled reference with its exact one-sided $P$ value. Control rank corr. is the Spearman correlation between the positions of the control samples and their sampling times, on paths built from the controls of the other donors.

| | | Shift, tclock | | | | Shift, RAPToR | | Direction | | Control |
|---|---|---|---|---|---|---|---|---|---|---|
| Comparison | Units | Pooled reference | $P$ | Floor | Control-only reference | Pooled | Control-only | $A$ | $P$ | rank corr. |
| IL-17A 1 ng/mL with TNF vs TNF | 7 | +0.37 [−0.26, +0.99] | 0.19 | 0.016 | +0.07 [−0.58, +0.72] | +0.39 | −0.27 | 0.48 | 0.016 | 0.98 |
| IL-17A 10 ng/mL with TNF vs TNF | 7 | +1.33 [+0.58, +2.09] | 0.016 | 0.016 | +1.23 [+0.26, +2.19] | +1.78 | +0.45 | 0.65 | 0.016 | 0.98 |
| Rhinovirus vs mock infection | 15 | +16.83 [+6.57, +27.09] | 0.0053 | $6.1 \times 10^{-5}$ | −3.76 [−8.96, +1.45] | +14.34 | −16.58 | 0.66 | $6.1 \times 10^{-5}$ | 0.91 |
| SM14 vs vehicle | 6 | +3.83 [−1.86, +9.52] | 0.12 | 0.031 | −3.11 [−6.54, +0.33] | −2.62 | −1.36 | 0.20 | 0.031 | 0.63 |
| LPS vs untreated | 6 | +5.17 [+3.08, +7.26] | 0.031 | 0.031 | −1.96 [−5.89, +1.97] | +6.58 | +1.11 | 0.41 | 0.031 | 0.02 |
| Vehicle vs untreated | 6 | +2.62 [−3.66, +8.90] | 0.47 | 0.031 | −0.66 [−6.73, +5.41] | +1.40 | −0.20 | 0.05 | 0.031 | 0.02 |
| SARS-CoV-2 vs mock, first donors (days) | 14 | +0.79 [−0.32, +1.90] | 0.15 | $1.2 \times 10^{-4}$ | +3.00 [+1.66, +4.35] | +1.78 | +1.94 | 0.58 | $1.2 \times 10^{-4}$ | 0.70 |
| SARS-CoV-2 vs mock, further donors (days) | 9 | −0.83 [−1.60, −0.07] | 0.039 | 0.0039 | −0.04 [−0.97, +0.90] | −0.44 | +0.47 | 0.64 | 0.0039 | 0.97 |

**Table S20.** Timing error as the reference is thinned, in the TNF arm of GSE129486 (seven donors; 0, 2, 4, 6, 8, 10, 12, 18 and 24 h). A sample whose own timepoint is not in the reference is placed on a path built from the other six donors, with that sample kept out of the gene filter and the centring. (**a**) All 126 designs, by the gap between the reference timepoints on either side of the sample. Nearer timepoint is the error of naming the nearer of those two timepoints; Mean error is position minus sampling time. (**b**) Five designs by time window, for tclock and for RAPToR given its recommended input on the same donors and timepoints. Errors are in hours.

**a**

| Gap (h) | Designs | Placements | Nearer timepoint (h) | Mean error (h) | Mean absolute error (h) | Between neighbours |
|---|---|---|---|---|---|---|
| 4 | 72 | 672 | 2.00 | +0.89 | 0.97 | 95% |
| 6 | 38 | 560 | 2.00 | +1.22 | 1.29 | 95% |
| 8 | 30 | 448 | 2.50 | +1.77 | 1.88 | 87% |
| 10 | 14 | 280 | 3.00 | +2.45 | 2.54 | 84% |
| 12 | 37 | 378 | 5.11 | +2.06 | 2.53 | 90% |
| 14 | 18 | 280 | 4.10 | +2.30 | 3.03 | 89% |
| 16 | 9 | 203 | 4.21 | +2.13 | 2.51 | 94% |
| 18 | 5 | 154 | 4.82 | +4.52 | 4.88 | 85% |
| 20 | 2 | 70 | 5.20 | +4.62 | 4.63 | 99% |
| 22 | 1 | 42 | 6.00 | +5.64 | 5.65 | 100% |

**b**

| | | | | | tclock | | | RAPToR | | |
|---|---|---|---|---|---|---|---|---|---|---|
| Reference timepoints | Sample taken at | Placements | Mean gap (h) | Nearer timepoint (h) | Mean error | Abs. error | Between | Mean error | Abs. error | Between |
| All other timepoints | All | 49 | 5.7 | 2.57 | +0.85 | 1.05 | 94% | +1.78 | 3.01 | 67% |
| | 2–6 h | 21 | 4.0 | 2.00 | +0.61 | 0.61 | 100% | +0.85 | 1.23 | 71% |
| | 8–12 h | 21 | 5.3 | 2.00 | +0.89 | 1.23 | 86% | +3.38 | 3.82 | 67% |
| | 18 h | 7 | 12.0 | 6.00 | +1.49 | 1.87 | 100% | −0.23 | 5.95 | 57% |
| 0, 4, 8, 12, 24 h | All | 28 | 6.0 | 3.00 | +0.76 | 0.81 | 100% | +0.43 | 1.84 | 93% |
| | 2–6 h | 14 | 4.0 | 2.00 | +0.63 | 0.67 | 100% | +0.50 | 0.89 | 100% |
| | 8–12 h | 7 | 4.0 | 2.00 | +0.38 | 0.41 | 100% | −0.10 | 1.08 | 86% |
| | 18 h | 7 | 12.0 | 6.00 | +1.40 | 1.48 | 100% | +0.83 | 4.49 | 86% |
| 0, 6, 12, 24 h | All | 35 | 7.2 | 2.80 | +0.88 | 1.62 | 94% | +1.23 | 1.79 | 89% |
| | 2–6 h | 14 | 6.0 | 2.00 | +1.33 | 1.33 | 100% | +1.54 | 1.57 | 86% |
| | 8–12 h | 14 | 6.0 | 2.00 | +1.00 | 1.34 | 93% | +0.80 | 0.85 | 100% |
| | 18 h | 7 | 12.0 | 6.00 | −0.26 | 2.77 | 86% | +1.49 | 4.08 | 71% |
| 0, 2, 10, 24 h | All | 35 | 10.4 | 3.20 | +2.79 | 3.17 | 80% | +2.57 | 4.57 | 60% |
| | 2–6 h | 14 | 8.0 | 3.00 | +2.53 | 2.53 | 86% | +2.65 | 3.94 | 71% |
| | 8–12 h | 14 | 11.0 | 2.00 | +3.58 | 3.75 | 64% | +2.96 | 4.55 | 50% |
| | 18 h | 7 | 14.0 | 6.00 | +1.75 | 3.28 | 100% | +1.64 | 5.87 | 57% |
| 0, 12, 24 h | All | 42 | 12.0 | 4.00 | +3.71 | 3.72 | 71% | +2.46 | 3.18 | 79% |
| | 2–6 h | 21 | 12.0 | 4.00 | +4.63 | 4.63 | 90% | +3.10 | 3.10 | 90% |
| | 8–12 h | 14 | 12.0 | 3.00 | +3.73 | 3.73 | 29% | +2.55 | 2.98 | 64% |
| | 18 h | 7 | 12.0 | 6.00 | +0.89 | 0.96 | 100% | +0.34 | 3.83 | 71% |

**Table S21.** Shifts known by design, built from the TNF arm of GSE129486 by entering a donor's own sample taken 2, 4 or 6 h earlier or later as the perturbed sample. Estimates are shift [95% interval] in hours with the donor as the unit, followed by the share of the true shift. Every sign-flip $P$ value of tclock on the pooled reference is 0.016, the floor for seven donors. $A$ is the agreement in direction on the pooled reference with its exact one-sided $P$ value; these comparisons hold a shift in time and nothing else.

| | | | tclock | | | | RAPToR | | | | Direction | |
|---|---|---|---|---|---|---|---|---|---|---|---|---|
| Shifted arm | Path through (h) | True | Pooled reference | | Control-only reference | | Pooled reference | | Control-only reference | | $A$ | $P$ |
| 2 h behind, at 4, 8 and 12 h | 0, 4, 8, 12 | −2 | −1.50 [−1.66, −1.35] | 75% | −1.49 [−1.76, −1.22] | 75% | −1.40 [−2.02, −0.77] | 70% | −1.61 [−2.20, −1.03] | 81% | 0.046 | 0.078 |
| 2 h ahead, at 2, 6 and 10 h | 0, 2, 6, 10 | +2 | +1.44 [+1.27, +1.61] | 72% | +1.30 [+1.03, +1.57] | 65% | +1.16 [+0.64, +1.69] | 58% | +1.30 [+0.58, +2.01] | 65% | 0.046 | 0.078 |
| 4 h behind, at 6 and 12 h | 0, 6, 12 | −4 | −2.62 [−3.35, −1.89] | 66% | −4.59 [−5.18, −4.01] | 115% | −2.72 [−3.73, −1.72] | 68% | −2.60 [−3.84, −1.37] | 65% | 0.074 | 0.016 |
| 6 h behind, at 12 and 24 h | 0, 12, 24 | −6 | −4.00 [−4.50, −3.50] | 67% | −2.55 [−3.11, −1.99] | 43% | −3.71 [−5.72, −1.69] | 62% | −2.40 [−4.96, +0.17] | 40% | 0.059 | 0.031 |
| 6 h ahead, at 6 and 18 h | 0, 6, 18 | +6 | +3.72 [+3.23, +4.22] | 62% | +4.07 [+3.01, +5.12] | 68% | +3.31 [+1.04, +5.58] | 55% | +5.51 [+4.55, +6.48] | 92% | 0.059 | 0.031 |

**Table S22.** Ablation. Two parts of the procedure are removed in turn, with everything else as in the primary analysis (pooled reference, 2000 genes, donor or replicate as the unit). Path not held out: the path on which a donor's samples are placed is built from every donor, its own included. No centring within donor: expression is centred per gene only. Estimates are shift [95% interval] in hours (h) or days (d); for the shifts known by design, built from the TNF arm of GSE129486 as in Supplementary Table S21, the share of the true shift follows. The sign-flip $P$ value of every shift known by design is 0.016 in all three columns.

| Comparison | Units | As in the primary analysis | Path not held out | No centring within donor |
|---|---|---|---|---|
| **The twelve comparisons** | | | | |
| RHOG knockout, CD8 (h) | 3 | −5.31 [−9.89, −0.74] | −5.14 [−10.13, −0.16] | −4.92 [−10.03, +0.19] |
| RHOG knockout, CD4 (h) | 3 | −4.74 [−8.30, −1.18] | −4.48 [−7.67, −1.29] | −4.22 [−6.77, −1.66] |
| NR4A1 knockout (h) | 3 | −2.27 [−3.74, −0.81] | −2.22 [−2.88, −1.56] | −2.09 [−2.75, −1.44] |
| SOCS3 knockout (h) | 3 | −3.75 [−5.04, −2.45] | −3.10 [−3.51, −2.70] | −3.31 [−3.76, −2.87] |
| NR4A1 + SOCS3 knockout (h) | 3 | −3.77 [−3.92, −3.61] | −3.69 [−3.86, −3.52] | −3.58 [−4.24, −2.92] |
| GSK-J4 (h) | 3 | −2.15 [−4.10, −0.21] | −2.30 [−4.60, +0.00] | −2.12 [−3.20, −1.05] |
| Rab35 vs scrambled siRNA (d) | 3 | +0.08 [−0.01, +0.17] | +0.07 [−0.07, +0.21] | +0.09 [−0.03, +0.21] |
| Scrambled siRNA vs lipid only (d) | 3 | −0.11 [−0.20, −0.02] | −0.10 [−0.17, −0.04] | −0.10 [−0.16, −0.05] |
| Rab35 siRNA vs lipid only (d) | 3 | −0.02 [−0.20, +0.15] | −0.03 [−0.22, +0.16] | −0.02 [−0.20, +0.17] |
| DMOG (h) | 7 | −2.83 [−3.57, −2.08] | −2.71 [−3.50, −1.91] | −2.51 [−3.23, −1.78] |
| Oleic acid (h) | 9 | +0.83 [−0.33, +1.99] | +0.66 [−0.36, +1.68] | +0.67 [−0.67, +2.01] |
| NICD3 (d) | 6 | +0.21 [−0.05, +0.47] | +0.09 [−0.09, +0.28] | +0.08 [−0.15, +0.31] |
| **Shifts known by design** | | | | |
| 2 h behind, at 4, 8 and 12 h (h) | 7 | −1.50 [−1.66, −1.35], 75% | −1.24 [−1.42, −1.07], 62% | −1.39 [−1.98, −0.81], 70% |
| 2 h ahead, at 2, 6 and 10 h (h) | 7 | +1.44 [+1.27, +1.61], 72% | +1.19 [+1.02, +1.36], 60% | +1.33 [+0.73, +1.92], 66% |
| 4 h behind, at 6 and 12 h (h) | 7 | −2.62 [−3.35, −1.89], 66% | −2.17 [−2.77, −1.57], 54% | −2.56 [−3.73, −1.39], 64% |
| 6 h behind, at 12 and 24 h (h) | 7 | −4.00 [−4.50, −3.50], 67% | −3.23 [−3.81, −2.65], 54% | −2.40 [−3.76, −1.03], 40% |
| 6 h ahead, at 6 and 18 h (h) | 7 | +3.72 [+3.23, +4.22], 62% | +2.91 [+2.36, +3.45], 48% | +2.33 [+0.90, +3.75], 39% |

**Table S23.** What the replicate numbers carry. (**a**) Agreement is the mean cosine between the deviations of two samples from the means of their arm and timepoint, for samples with the same donor or number minus samples with different ones, over pairs of samples from different arms or timepoints. The $P$ value is from 9999 permutations of the labels within every arm and timepoint. The two series that name donors are given for comparison. (**b**) The comparisons of the three series that number their replicates, analysed as deposited and after 1000 random matchings of the numbers. The range holds the central 95% of the estimates; the last two columns give the share of matchings in which the three units agreed in sign with one another and in which the 95% interval excluded zero.

| Series | Sample sheet | Units | Samples | Agreement | s.d. of the null | $P$ |
|---|---|---|---|---|---|---|
| GSE266618 CD8 | Donors named | 3 | 30 | 0.718 | 0.058 | 0.0001 |
| GSE266618 CD4 | Donors named | 3 | 30 | 0.726 | 0.057 | 0.0001 |
| GSE165998 | Donors named | 7 | 49 | 0.554 | 0.026 | 0.0001 |
| GSE272885 | Replicates numbered | 3 | 48 | 0.014 | 0.003 | 0.0001 |
| GSE305767 | Replicates numbered | 3 | 21 | 0.352 | 0.058 | 0.0001 |
| GSE209876 | Replicates numbered | 3 | 45 | 0.415 | 0.032 | 0.0001 |

| Comparison | As deposited | Median | Range | All units agree | Interval excludes zero |
|---|---|---|---|---|---|
| NR4A1 knockout (h) | −2.27 [−3.74, −0.81] | −2.49 | −2.79 to −2.19 | 100% | 96% |
| SOCS3 knockout (h) | −3.75 [−5.04, −2.45] | −3.50 | −3.81 to −3.09 | 100% | 98% |
| NR4A1 + SOCS3 knockout (h) | −3.77 [−3.92, −3.61] | −3.90 | −4.12 to −3.67 | 100% | 100% |
| GSK-J4 (h) | −2.15 [−4.10, −0.21] | −2.15 | −2.60 to −1.46 | 73% | 19% |
| Rab35 vs scrambled siRNA (d) | +0.08 [−0.01, +0.17] | +0.08 | +0.04 to +0.12 | 51% | 13% |
| Scrambled siRNA vs lipid only (d) | −0.11 [−0.20, −0.02] | −0.11 | −0.14 to −0.07 | 84% | 27% |
| Rab35 siRNA vs lipid only (d) | −0.02 [−0.20, +0.15] | −0.02 | −0.04 to +0.00 | 8% | 1% |
